# A stem cell-derived IGF niche program protects muscles from cancer cachexia

**DOI:** 10.64898/2026.12.13.773650

**Authors:** Melania Murolo, Patrícia Duarte, Priscilla Thomas Lopes, Lucia Acampora, Vincent Laville, Matthieu Dos Santos, Glenda Comai, Daniela Di Girolamo, Shahragim Tajbakhsh

## Abstract

Cancer cachexia causes progressive skeletal muscle wasting, limits treatment tolerance and lacks effective therapies. Yet skeletal muscles differ in vulnerability, suggesting that naturally resistant muscles may reveal local programs that protect against systemic catabolic stress. Using the Lewis lung carcinoma mouse model, we show that resistant cranial muscle remains preserved while limb muscle undergoes atrophy and atrogene induction. At single-cell resolution, we identify muscle stem cells as key determinats of resistance. Resistant muscle stem cells maintain mitochondrial integrity, autophagic-lysosomal capacity, and activation competence under cachectic stress, whereas limb stem cells undergo organelle and functional collapse. Cell-cell communication analysis identified disease-induced niche rewiring in resistant muscles, in which IGF signalling is selectively maintained and becomes stem cell-derived. Mechanistically, acute IGF1R inhibition induced FoxO-atrogene activation and fibre atrophy in otherwise protected muscle, demonstrating that this pathway is required to maintain protection under cachexia. These findings define a stem cell-niche resistance program that modulates cachexia outcome and highlight local IGF signalling as a potential target to preserve muscle mass, while cautioning against systemic IGF1R inhibition in cancer therapy.

## INTRODUCTION

Cancer cachexia is a major cause of morbidity in patients with advanced malignancies, reducing treatment tolerance, functional independence and survival (Di Girolamo & Tajbakhsh, 2022). Despite extensive efforts to define tumour-derived inflammatory and metabolic drivers of wasting, no effective therapy has yet emerged that durably prevents or reverses skeletal muscle loss. A major reason may be that cachexia is usually approached as a uniform systemic syndrome, even though skeletal muscles do not respond uniformly to the same tumour burden. Some muscles undergo severe wasting whereas others remain comparatively preserved within the same organism under equivalent systemic disease burden (Alves *et al*, 2021; Delfinis *et al*, 2022). This tissue-selective pattern suggests that local cellular programs can modify cachectic outcome and may reveal endogenous mechanisms for preserving muscle integrity under systemic disease stress. Defining these programs and the resident cell populations that encode them is therefore a critical step toward new strategies to prevent muscle failure in cancer.

At the molecular level, cachectic muscle wasting involves FoxO-dependent induction of E3 ubiquitin ligases Atrogin-1 (*Fbxo32*) and MuRF1 (*Trim63*), proteasomal degradation and mitochondrial dysfunction that impair bioenergetics and amplify catabolic signalling (Romanello *et al*, 2010). A tightly controlled autophagic-lysosomal system is essential for mitochondrial quality control and stem cell quiescence under stress, but its dysregulation can further amplify tissue degeneration (Penna *et al*, 2013). How these interconnected processes are differentially regulated across muscles in the same cachectic host remains poorly understood.

Attenuation of IGF1 signalling is a major contributor to anabolic resistance in cachexia (Ahmad *et al*, 2022). Beyond its systemic endocrine functions, IGF signalling can operate locally within the muscle niche, where it influences anabolic state, cell survival, and regenerative responses (Khan *et al*, 2025). Whether local IGF signalling contributes to tissue-selective resistance during cancer cachexia, and which cell types sustain this signal under tumour burden, remain unknown.

Muscle stem cells (MuSCs) are established mediators of regeneration but are increasingly recognised as regulators of tissue homeostasis through metabolic support, extracellular matrix remodelling and niche signalling (Lepper *et al*, 2011; Verma *et al*, 2018). Because MuSCs exhibit marked anatomical heterogeneity shaped by distinct developmental transcription factor networks (Sambasivan *et al*, 2009), they are positioned to encode differential cellular responses to systemic stress. We therefore reasoned that tissue-selective protection from cancer cachexia might arise, at least in part, from intrinsic differences in MuSC state and function. Subsets of cranial MuSCs display enhanced proliferative capacity and disease resistance compared with limb counterparts (Girolamo *et al*, 2024; Evano *et al*, 2020; Taglietti *et al*, 2023). Extraocular muscles (EOMs) provide a tractable model in Duchenne Muscular Dystrophy, Amyotrophic Lateral Sclerosis, and ageing, as they remain structurally preserved while limb muscles degenerate (Stuelsatz *et al*, 2015; Valdez *et al*, 2012), a resistance linked to distinct metabolic properties, robust mitochondrial function and a uniquely competent MuSC compartment (Girolamo *et al*, 2024; Taglietti *et al*, 2023; Stuelsatz *et al*, 2015; Fischer *et al*, 2002). Whether these properties extend to systemic tumour-induced wasting, and whether they reflect a generalisable stem-cell resilience program, has not been investigated. Thus, disease-spared muscles offer a translational discovery strategy. Instead of starting from pathways that drive wasting, they allow identification of endogenous mechanisms that successfully maintain tissue integrity despite chronic pathological stress.

Here, we use extraocular muscles as a naturally resistant skeletal muscle group to discover cellular and molecular programs that preserve muscle integrity during cancer cachexia. By comparing this resistant muscle with cachexia-vulnerable hindlimb muscle, we identify MuSC-intrinsic organelle resilience, preserved activation competence, and selective maintenance of a locally acting IGF signalling axis as features of a protected muscle state. These findings shift the focus from EOMs as an anatomical exception to resistant muscles as biological templates for defining mechanisms that could be induced in vulnerable muscles.

## RESULTS

### Naturally resistant and vulnerable muscles reveal divergent responses to cancer cachexia

To address differential muscle responses to cancer cachexia, we compared muscles with distinct physiological and developmental properties. Specifically, we analysed extraocular muscles (EOMs) and *Tibialis anterior* (TA), a limb muscle susceptible to atrophic remodeling. LLC1 cells were implanted in the intrascapular region of C57BL/6N mice, and EOM and TA muscles were collected 25 days post-injection, a time point associated with established systemic cachexia and characterised by overall body weight loss (Li *et al*, 2024) (5-25%; Figure 1A, B).

**Figure 1.**
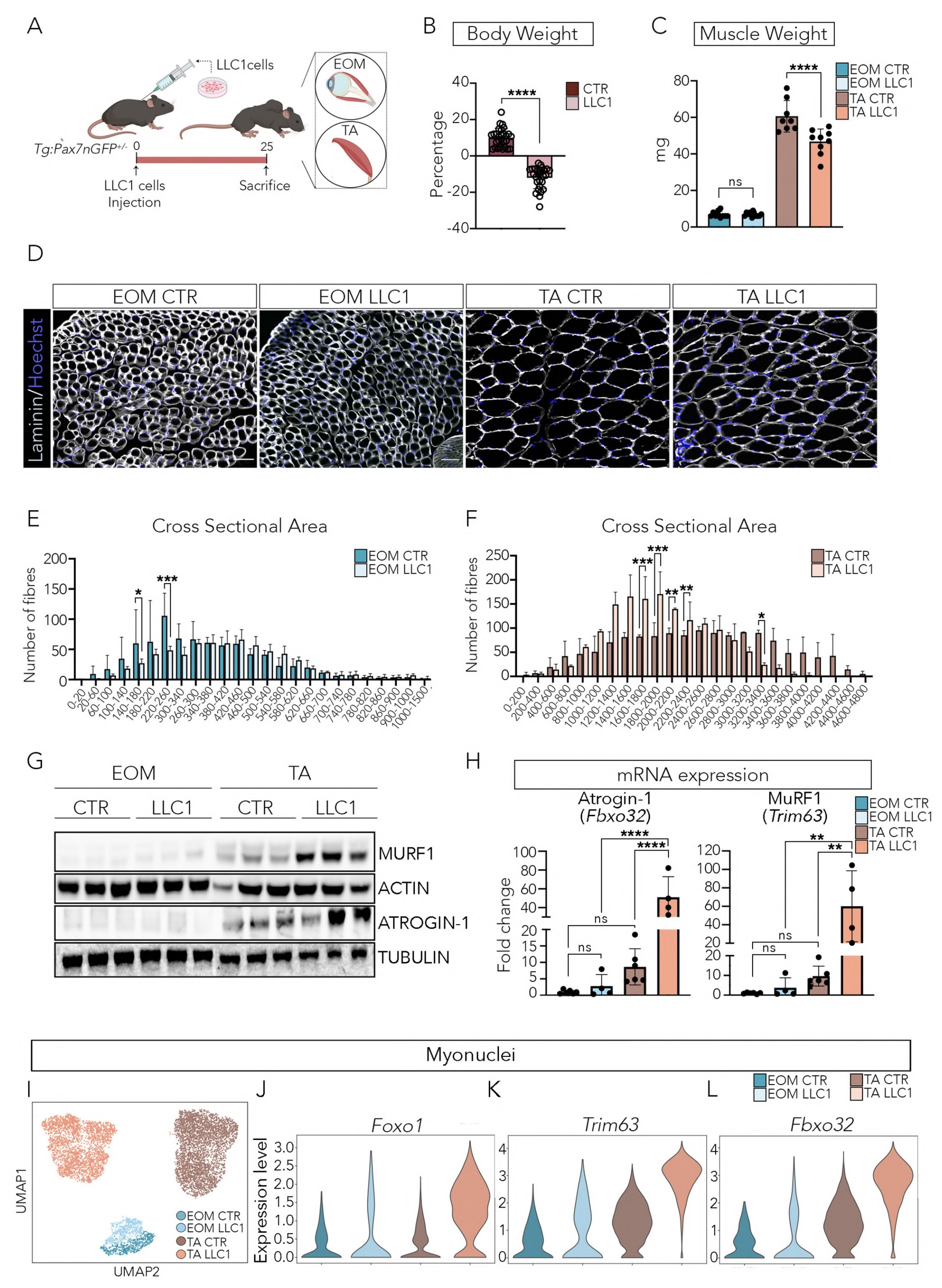
Naturally resistant muscle is spared from cancer cachexia-dependent muscle wasting. **(A)** Scheme of LLC1 cachexia model. LLC1 cells or PBS were injected subcutaneously into the intrascapular region. EOM and TA muscles were collected 25 days post injection for further analysis. **(B)** Percentage of body weight 25 days following PBS or LLC1-injection compared to day 0 after tumour resection (control: n=28; cachexia: n=26). **(C)** Histogram representing muscle weight expressed in mg (EOM CTR: n= 10; EOM LLC1: n=11; TA CTR: n=8; TA LLC1: n=9). **(D)** Immunostaining for Laminin (white) and Hoechst (blue) on EOM and TA cryosections from control and tumour-bearing mice. Scale bar, 50µm. **(E-F)** Cross sectional area of EOM and TA muscles (n=3/group). **(G)** Western blot analysis of EOM and TA muscle proteins. Actin and Tubulin were used for normalisation of protein loading (n=3/group). **(H)** Fold-change analysis of Atrogin-1 (*Fbxo32*) and MuRF1 (*Trim63*) gene expression by RT-qPCR (control: n=6/muscle type; cachexia: n=4/muscle type). **(I)** UMAP representation of myonuclei subclustering from snRNA-seq dataset of control and cachectic EOM and TA muscle. **(J-L)** Violin plots showing *Foxo1*, Atrogin-1 (*Fbxo32*) and MuRF1 (*Trim63*) gene expression in myonuclei clusters of control and cachectic EOM and TA muscle. Data are mean±s.d. One-way ANOVA test, except in 1B, where Two-tailed unpaired Student’s t-test was used and in 1E-F where two-way ANOVA test was used; ns, non-significant (P>0.05), *P<0.05, **P<0.01, ***P<0.001, ****P<0.0001.

Despite exposure to the same tumour burden and systemic weight loss, TA muscles displayed a pronounced reduction in muscle mass, whereas EOMs showed no significant loss of muscle weight (Figure 1C). Histological analysis revealed the expected cachectic phenotype in TA muscles, characterised by reduced myofibre cross-sectional area, whereas EOM myofibres were preserved and, unexpectedly, exhibited a significant increase in size (Figure 1D, E). Cachexia did not induce substantial immune infiltration nor overt histopathological alterations (Figure S1A). These findings indicate that susceptibility to cancer cachexia differs between muscle groups despite identical systemic conditions and identify EOMs as resistant to cachexia-induced wasting.

### Resistant muscle suppresses catabolic transcriptional remodeling during cachexia

To investigate the molecular basis underlying these divergent phenotypic outcomes, we examined the expression of the E3 ubiquitin ligases Atrogin-1 (*Fbxo32*) and MuRF1 (*Trim63*), key regulators of muscle proteolysis and canonical markers of cachexia-induced atrophy. Following LLC1-induced cachexia, TA muscles showed increased expression of the atrogenes Atrogin-1 and MuRF1 at both protein and transcript levels (Figure 1G, H). Importantly, TA muscles already exhibited higher basal expression of these genes under control conditions compared with EOMs, indicating an intrinsically elevated proteolytic state. In contrast, EOMs maintained low basal levels of atrogenes that remained largely unchanged despite systemic disease (Figure 1G, H). These results suggest that differences in cachexia susceptibility are pre-encoded at steady state and subsequently amplified by pathological stress.

To further characterise the transcriptional remodelling at the cellular level, we performed single-nuclei RNA-seq (snRNA-seq) on EOM and TA muscles collected 25 days after LLC1 injection. Unsupervised clustering identified the major muscle-resident cell populations, with myonuclei representing the predominant cluster, as expected (Figure S1B). Subclustering of myonuclei revealed marked transcriptional heterogeneity in TA samples, with clear separation between control and cachectic conditions, whereas myonuclei from EOMs clustered closely regardless of disease state (Figure 1I), indicating minor transcriptional perturbation.

Differential gene expression analysis (DEGs) corroborated muscle-specific transcriptional differences, with the TA showing the highest number of significantly regulated genes (Figure S1C-D). Cachectic TA myonuclei displayed robust upregulation of genes associated with muscle wasting and metabolic stress, including *Foxo1* (Reed *et al*, 2012), *Fbxo32* (Yuan *et al*, 2015), *Trim63* (Yuan *et al*, 2015), and additional cachexia-associated markers(Zhang *et al*, 2024; Sinam *et al*, 2022; Laskin *et al*, 2024; Leduc-Gaudet *et al*, 2021) (Figure S1E). In contrast, EOM myonuclei did not exhibit induction of canonical atrophy-related genes in response to cachexia (Figure S1E). Violin plots confirmed a strong enrichment of *Foxo1*, Atrogin-1 (*Fbxo32*), and MuRF1 (*Trim63*) expression in TA myonuclei compared to EOMs, both at baseline and following LLC1 injection (Figure 1J-L).

Gene ontology analysis further highlighted divergent transcriptional programs engaged during cachexia. In TA myonuclei, cachexia was associated with enrichment of pathways related to ubiquitin-mediated proteolysis and proteasome-dependent catabolism, consistent with active muscle wasting (Sandri, 2016) (Figure S1F, bottom). In contrast, EOM myonuclei showed relative downregulation of metabolic and catabolic processes, reinforcing the notion that EOMs suppress the transcriptional response typically associated with cachexia (Figure S1F, top).

Collectively, these results demonstrate that resistant muscle suppresses catabolic transcriptional remodeling at both tissue and cellular levels and that this protection reflects intrinsic muscle-resident programs rather than reduced exposure to systemic cachectic cues.

### Stem cells from resistant muscle maintain mitochondrial reserve during cachectic stress

Given the pronounced resistance of EOMs to cachexia-induced atrophy and the intrinsic suppression of catabolic programs observed in their myonuclei, we next investigated whether these differences extend to the MuSC compartment. Quiescent MuSCs were isolated by fluorescence-activated cell sorting (FACS) from EOM and TA muscles of control and LLC1-bearing mice and profiled immediately by single-cell RNA sequencing (scRNA-seq).

UMAP projection revealed that MuSCs from control and cachectic EOMs clustered closely together, indicating limited transcriptional divergence in response to disease (Figure 2A). In contrast, MuSCs from TA muscles segregated by condition, with cachectic TA MuSCs forming a distinct cluster from the control (Figure 2A). These observations suggest that cachexia induces a more profound transcriptional reprogramming in MuSCs from susceptible muscles than in those from EOMs.

**Figure 2.**
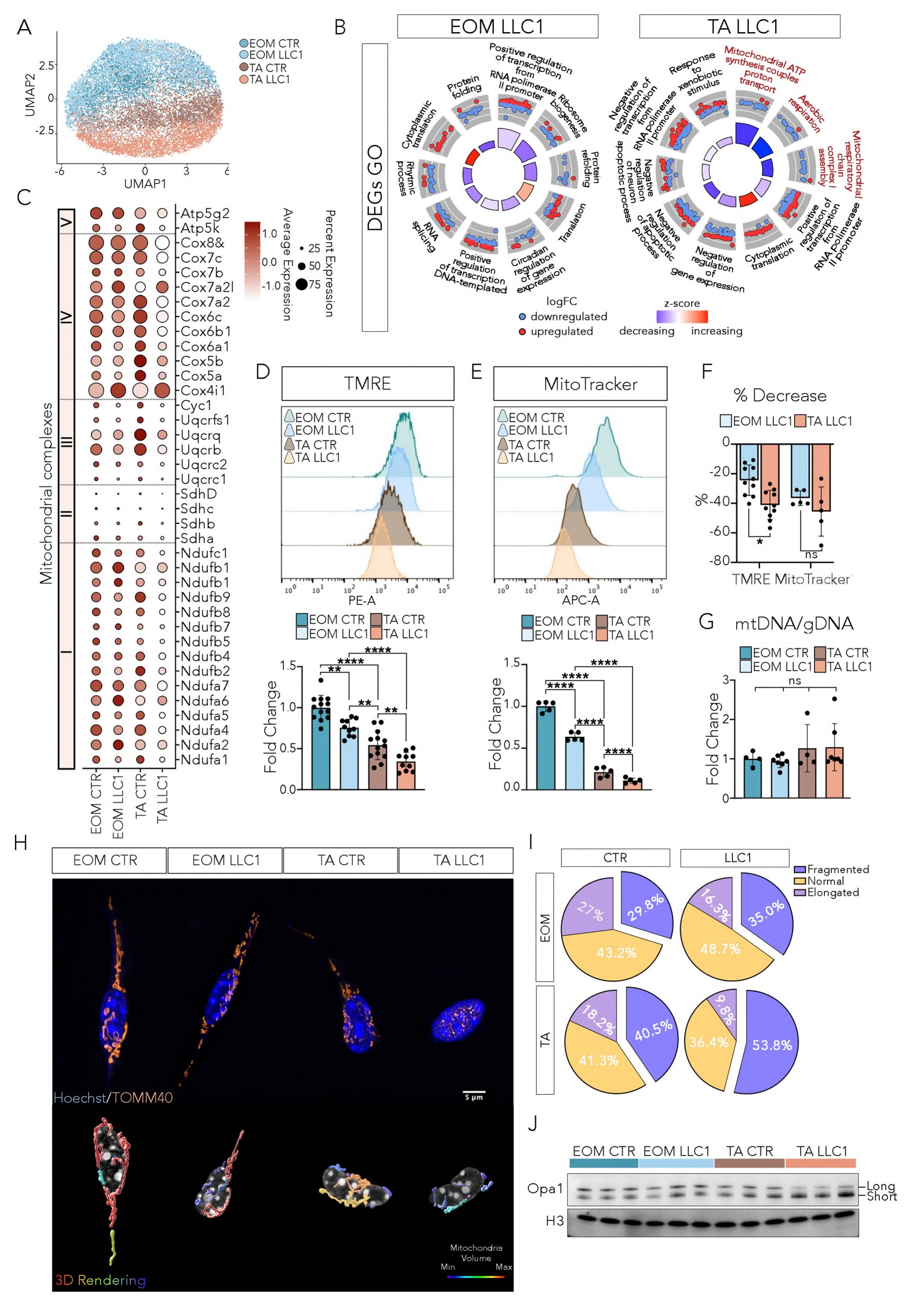
Stem cells from resistant muscle preserve mitochondrial metabolism during cancer cachexia. **(A)** UMAP representation of scRNA-seq data of EOM and TA MuSCs isolated from control and LLC1-bearing mice. **(B)** GO Circle visualisation of ten of the most relevant functional categories in EOM (left) and TA (right) MuSCs from tumour bearing mice. Outer circle shows the log2 fold change (FC) of genes in each category; height of inner bar plot indicates significance level of GO term (*P* value), and colour represents Z score. **(C)** Dot plot visualisation of genes encoding subunits of the mitochondrial respiratory complexes in our scRNA-seq dataset. Dot colour represents the average expression, while dot size reflects the percentage of the MuSC population expressing the analysed genes. **(D-E)** Histogram plots of TMRE (D) and MitoTracker (E) staining performed on freshly isolated MuSCs from control and cachectic EOM and TA muscles analysed by flow cytometry. The relative quantification is expressed as fold change in the bar charts below (TMRE: control: n=13/muscle type; cachexia: n=10/muscle type) (MitoTracker: n=5/group). **(F)** Percentage of decrease of TMRE and MitoTracker signal analysed by flow cytometry in cachectic EOM and TA MuSCs compared to their controls (EOM LLC1 versus EOM CTR; TA LLC1 versus TA CTR) (TMRE: n=10; MitoTracker: n=5). **(G)** Quantification of mtDNA/gDNA expressed as fold change. Mt- and gDNA extraction was performed immediately following MuSC isolation (control: n=4/muscle type; cachexia: n=7/muscle type). **(H)** Immunostaining for TOMM40 (orange) and Hoechst (blue) on control and cachectic EOM and TA MuSCs (upper panel) and 3D-Rendering of mitochondria network (lower panel) on MuSCs 12 h post-plating. Scale bar 5 µm. **(I)** Pie charts illustrating the percentage of cells with “elongated”, “normal” and “fragmented” mitochondria, analysed using machine learning algorithms (EOM CTR: n= 8; EOM LLC1: n=9; TA CTR: n=8; TA LLC1: n=8). **(J)** Western blot for OPA1. Proteins were extracted from freshly isolated MuSCs from control and cachectic mice. H3 was used for normalisation of protein loading. Every lane is a pool of 4 mice (n=12/group). Data are mean±s.d. One-way ANOVA test except for 2F where Multiple paired t tests were used and 2I where two-way ANOVA test was used; ns, non-significant (P>0.05), *P<0.05, **P<0.01, ****P<0.0001.

Gene ontology analysis of differentially expressed genes showed that cachectic TA MuSCs exhibited significant downregulation of pathways related to mitochondrial metabolism and oxidative phosphorylation, whereas cachectic EOM stem cells showed more balanced transcriptional changes involving both up- and down-regulated genes, consistent with an adaptive rather than degenerative response (Figure 2B). Analysis of genes encoding subunits of the mitochondrial respiratory complexes further highlighted this contrast, where expression of these genes was broadly reduced in cachectic TA MuSCs, prominently in complex I and IV, but largely preserved in EOM stem cells under the same conditions (Figure 2C).

To infer functional metabolic pathway activity at the single-cell level, we applied the scMetabolism pipeline (Wu *et al*, 2022), which maps expressed genes to defined pathways and scores their activity per cell. While both MuSC populations displayed reduced glycolytic and tricarboxylic acid cycle activity during cachexia, oxidative phosphorylation activity was selectively maintained in EOM stem cells (Figure S2A). In contrast, TA MuSCs exhibited a near-complete collapse of metabolic pathway activity across all modules (Figure S2A), indicating a profound metabolic impairment in cachexia-susceptible MuSCs.

We next examined whether these transcriptional changes were reflected in mitochondrial alterations (Figure 2D-E). Measurement of mitochondrial membrane potential using TMRE staining followed by flow cytometry analysis showed that MuSCs from EOMs exhibited higher mitochondrial activity than TA MuSCs under homeostatic conditions (+45.6%; Figure 2D). Upon cachexia, mitochondrial membrane potential declined in both populations, but the reduction was markedly greater in TA MuSCs (EOM: -24.3%; TA: -41.1%; Figure 2D, F). Similarly, assessment of mitochondrial mass using MitoTracker staining showed that EOM stem cells contained significantly higher mitochondrial content at baseline compared with those in TA (+78.6%; Figure 2E). Although cachexia reduced mitochondrial mass in both populations, the decrease was more pronounced in TA MuSCs (EOM: -36.4%; TA: -47.7%; Figure 2E, F). Importantly, both mitochondrial activity and mass in cachectic EOM stem cells remained substantially higher than in TA MuSCs under control conditions, underscoring the superior metabolic capacity of EOM stem cells, even under cachectic stress (TMRE = +28.1%; MitoTracker = +66.4% relative to TA control; Figure 2D-E).

The underlying cause of the observed changes in mitochondrial mass could arise from either variations in the number of mitochondria per cell or alterations in mitochondrial dynamics. To distinguish between these possibilities, we measured mitochondrial DNA copy number, normalised to genomic DNA, as an indicator of mitochondrial quantity per cell. No significant differences were detected across conditions or muscle groups (Figure 2G), suggesting that changes in mitochondrial content were driven by alterations in mitochondrial dynamics.

Consistent with this interpretation, analysis of mitochondrial morphology revealed pronounced remodeling in cachectic MuSCs. Immunostaining for the outer mitochondrial membrane protein TOMM40 combined with confocal microscopy and automated image analysis demonstrated a shift toward shorter, more spherical mitochondria in both populations, indicative of increased fission, with changes being substantially more pronounced in TA MuSCs (Figure 2H; Figure S2B, C). This morphological shift is consistent with a potential mechanism of mitochondrial fragmentation that could account for the observed decline in mitochondrial mass and activity (Jheng *et al*, 2012) (Figure 2D-F).

To further assess alterations in mitochondrial dynamics, we used an imaging-based screening pipeline to quantitatively evaluate the percentage of the population with altered mitochondria based on mitochondrial morphology (Cretin *et al*, 2021). MuSCs analysed 12 h post-plating were classified as “fragmented”, “normal” or “elongated” using machine learning algorithms trained on defined mitochondrial morphology classes. The percentage of cells with fragmented mitochondria was significantly increased only in cachectic TA MuSCs (Figure 2I, Figure S2D). Interestingly, this percentage was already higher in MuSCs from control TA compared with EOMs, which showed higher percentage of cells with elongated mitochondria (Figure 2I, Figure S2D). This suggests that a larger proportion of cells in the TA MuSC population experienced more pronounced mitochondrial fission during cancer cachexia.

Three-dimensional reconstruction of mitochondrial networks revealed a marked accumulation of small-volume mitochondrial networks in cachectic TA MuSCs, whereas EOM stem cells retained fewer but larger interconnected networks, indicative of preserved mitochondrial architecture (Figure 2H, Figure S2E). At the molecular level, this difference was accompanied by a selective reduction of the long, active isoform of OPA1 exclusively in cachectic TA MuSCs, together with accumulation of the cleaved, inactive form, consistent with enhanced mitochondrial fission (Ge *et al*, 2020) (Figure 2J, Figure S2F).

Finally, because mitochondrial fission has been linked to reactive oxygen species (ROS) generation, we examined mitochondrial redox homeostasis in MuSCs. Analysis of antioxidant gene expression in our scRNA-seq dataset revealed only mild reductions in EOM stem cells during cachexia, whereas TA MuSCs were more strongly affected (Figure S2G). We then measured mitochondrial and cellular ROS in freshly isolated MuSCs using MitoSOX and

CellROX probes, respectively (Figure S2H–J). Although absolute mitochondrial ROS levels were modest across all conditions, the total MitoSOX signal per cell was higher in EOM stem cells (Figure S2H), reflecting differences in mitochondrial content. However, quantification normalised to mitochondrial mass showed elevated ROS per unit mitochondrial mass in TA MuSCs at baseline and during cachexia (Figure S2I), indicating a higher oxidative burden. In contrast, total cellular ROS was comparable across populations (Figure S2J), indicating that these differences primarily reflect mitochondrial dysfunction rather than global oxidative stress.

Together, these data demonstrate that MuSCs from EOMs preserve mitochondrial metabolism, architecture, and function under systemic disease, whereas MuSCs from susceptible muscles undergo profound metabolic and structural mitochondrial collapse. These findings suggest that the MuSC metabolic state is a determinant of muscle susceptibility to cancer cachexia.

### Autophagic-lysosomal reserve distinguishes resistant from vulnerable muscle stem cells

Because mitochondrial integrity is tightly linked to autophagic and lysosomal function, we next investigated whether differences in autophagy contribute to the divergent responses of EOM and TA MuSCs during cancer cachexia. Lysosomes play a crucial role in maintaining stem cell quiescence and participate in the autophagic clearance of damaged fragmented mitochondria (Kobayashi *et al*, 2019; Loeffler *et al*, 2019). Analysis of scRNA-seq data revealed that genes involved in autophagosome formation were similarly expressed in control EOM and TA MuSCs and were upregulated in both populations during cachexia (Figure 3A). In contrast, genes regulating lysosome biogenesis, organisation, and activity were consistently expressed at higher levels in EOM stem cells at baseline and further enriched during cachexia (Figure 3A).

**Figure 3.**
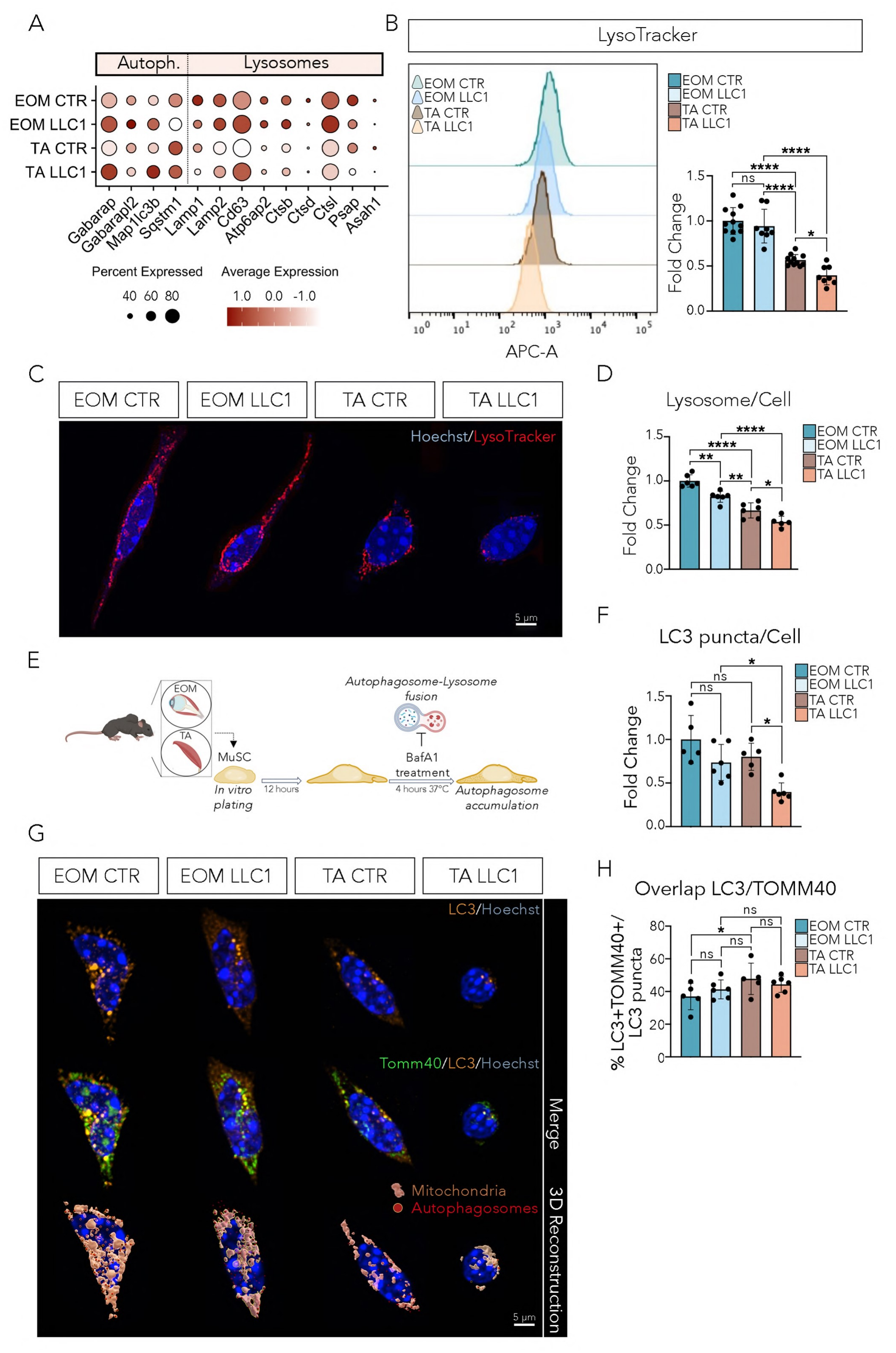
Autophagic-lysosomal reserve distinguishes stem cells from resistant muscle. **(A)** Dot plot visualisation of autophagosome (Autoph, autophagosomes) and lysosome genes in our scRNA-seq dataset. Dot colour represents the average expression, while dot size reflects percentage of MuSC population expressing the analysed genes. **(B)** Histogram plot of LysoTracker performed on freshly isolated MuSCs from control and cachectic EOM and TA and analysed by flow cytometry. The relative quantification is expressed as fold change (right) (control: n=11/muscle type; cachexia: n=8/muscle type). **(C)** Staining using LysoTracker (red) and Hoechst (blue) on control and cachectic EOM and TA MuSCs 12 h post-plating. Scale bar 5 µm. **(D)** Quantification of lysosome number per cell by automated image analysis based on LysoTracker staining in C using Harmony software. (EOM CTR: n= 6; EOM LLC1: n=6; TA CTR: n=6; TA LLC1: n=5). **(E)** Scheme representing Bafilomycin (BafA1) treatment on control and cachectic EOM and TA MuSCs *in vitro*. 12 h post-plating MuSCs were exposed to BafA1 for 4 h to impair autophagosome-lysosome fusion and analyse autophagosome maximal generation, before fixation. **(F)** Bar plot representing LC3 puncta/cell by automated image analysis based on LC3 staining in G (control: n=5/muscle type; cachexia: n=6/muscle type). **(G)** Immunostaining using antibodies against LC3 (red), TOMM40 (green) and Hoechst (blue) on control and cachectic EOM and TA MuSCs following BafA1 treatment (upper panels), as in E. 3D-rendering of autophagosomes and mitochondria (lower panel) using Imaris software. Scale bar 5 µm. **(H)** Bar plot representing the percentage of autophagosomes overlapping with TOMM40 signal normalised on total LC3 puncta (control: n=5/muscle type; cachexia: n=6/muscle type). Data are mean±s.d. One-way ANOVA test; ns, non-significant (P>0.05), *P<0.05, **P<0.01, ****P<0.0001.

To directly assess lysosomal content, freshly isolated MuSCs were stained with LysoTracker, a fluorescent probe that labels acidic intracellular compartments, and analysed by flow cytometry. MuSCs from control EOM exhibited significantly higher lysosomal signal than those from TA at steady state (+43.5%; Figure 3B), mirroring the pattern observed for mitochondrial mass and activity (Figure 2D, E). During cachexia, lysosomal content was sharply reduced in TA MuSCs compared to control (−29.7%), whereas EOM stem cells maintained high LysoTracker signal, resulting in lysosomal levels in cachexia that exceeded those of control TA MuSCs (+39.9%; Figure 3B). Immunostaining performed 12 h post-plating confirmed that, although cachexia reduced lysosome number in both populations, EOM stem cells retained a higher number of lysosomes per cell than TA MuSCs under both conditions (Figure 3C, D).

We next examined the expression of core autophagy regulators. *Atg5* (autophagy-related 5) expression was selectively reduced in TA MuSCs during cachexia, whereas *Map1lc3b* (Microtubule-associated protein 1A/1B-light chain 3; Lc3b) was upregulated in both populations, consistent with induction of autophagic processes (Figure S3A, B). To assess autophagic flux, MuSCs were treated with Bafilomycin A1 to block autophagosome-lysosome fusion (Figure 3E). Quantification of LC3 puncta revealed that autophagosome accumulation was significantly reduced in cachectic TA MuSCs, indicating impaired autophagic capacity, whereas EOM stem cells maintained autophagosome accumulation comparable to control conditions (Figure 3F-G).

To assess autophagic clearance of fragmented mitochondria, we performed 3D rendering of the mitochondria–autophagosome network and quantified the proportion of LC3 puncta colocalising with TOMM40, normalised to the total number of autophagosomes. Three-dimensional reconstruction of autophagosomes and mitochondria showed no major differences in mitochondrial-autophagosome colocalisation across conditions (Figure 3G-H). However, TA MuSCs exhibited a higher proportion of mitochondria associated with autophagosomes relative to those in control EOM, suggesting accumulation of damaged mitochondria that may be inefficiently cleared (Figure 3G, H). In contrast, cachectic TA MuSCs showed no increased colocalisation despite pronounced mitochondrial fragmentation, indicating defective autophagic clearance under cachectic stress (Figure 3G, H).

Collectively, these results demonstrate that MuSCs from EOMs maintain a more robust autophagic-lysosomal system both at baseline and during cachexia. Given the pivotal role of lysosomes in regulating stem cell quiescence (Kobayashi *et al*, 2019; Loeffler *et al*, 2019), preservation of proteostasis and organelle clearance capacity likely contributes to the maintenance of mitochondrial function and to the resilience of these stem cells under systemic disease conditions.

### Resistant muscle stem cells retain activation and migratory competence under cachectic stress

The preservation of mitochondrial metabolism and autophagic capacity in EOM stem cells suggested that these cells may also retain functional competence during cancer cachexia. To test this hypothesis, we assessed multiple functional parameters of MuSC activation using *ex vivo* assays. First, we analysed side scatter area (SSC-A) by flow cytometry as a proxy for cellular complexity. While MuSCs isolated from cachectic TA muscles displayed a significant reduction in SSC-A compared with controls, those from EOMs maintained comparable values under cachectic and control conditions (Figure 4A), indicating better preservation of cellular integrity. To determine whether this resistance extended to other muscle-resident progenitors, we performed parallel analyses on FAPs. Although FAP abundance was higher in EOM than TA muscles under both conditions (Figure S4A), cachexia induced a reduction in cellular complexity in FAPs from both muscle groups, with a markedly stronger effect in TA-derived FAPs (Figure S4B), thereby pointing to the relative resilience of EOM progenitor populations beyond MuSCs.

**Figure 4.**
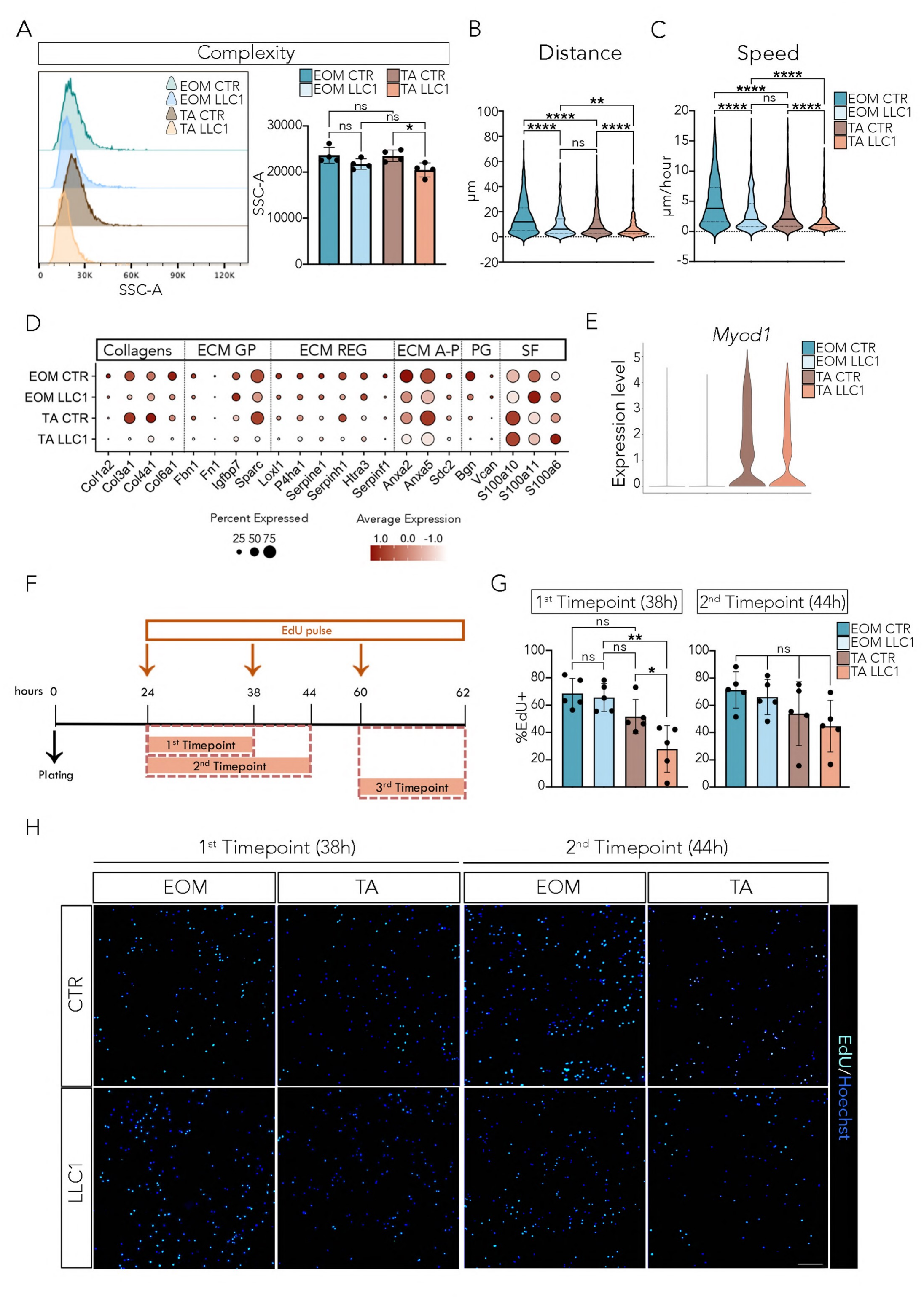
Stem cells from resistant muscle retain activation and migratory competence during cancer cachexia. **(A)** Histogram (left) and quantification (right) of Side Scatter (SSC-A) of Pax7-nGFP+ MuSCs from control and cachectic EOM and TA muscles analysed by flow cytometry (n=4/group). **(B)** Distance measured in µm between time frames. EOM and TA MuSCs have been live-imaged for 6 h starting 16 h post-plating (control: n=4/muscle type; cachexia: n=3/muscle type; 507-744 cells analysed/group). **(C)** Migration speed measured as µm/h of EOM and TA MuSCs *in vitro* as in B (control: n=4/muscle type; cachexia: n=3/muscle type; 507-744 cells analysed/group). **(D)** Dot plot visualisation of differentially expressed matrisome components in EOM and TA MuSCs from our scRNA-seq dataset. ECM, extracellular matrix; GP, glycoproteins; REG, regulators; A-P, affiliated proteins; PG, proteoglycans; SF, secreted factors. **(E)** Violin plot representing the expression of *Myod1* in EOM and TA MuSCs from control and LLC1-injected mice. **(F)** Scheme of *ex vivo* proliferation assay. EOM and TA MuSCs, from control or LLC1-injected mice, were isolated by FACS and cultured as indicated. Cells were pulsed with EdU once (timepoints 1, 3) or twice (timepoint 2) as indicated in scheme, prior fixation. **(G)** Percentage of EdU+ MuSCs after 38 h (1^st^ timepoint; left) and 44 h (2^nd^ timepoint; right) in culture as shown in F. MuSCs were exposed to 10^-7^ M EdU overnight starting 24 h post-plating. For the 2^nd^ timepoint, MuSCs were further pulsed with 10^-6^ M EdU for 6 h (n=5/group). **(H)** Representative images of MuSCs from the first two timepoints described in F, stained for Hoechst and EdU. Scale bar, 50µm. Data are mean±s.d. One-way ANOVA test; ns, non-significant (P>0.05), *P<0.05, **P<0.01, ****P<0.0001.

Since a reproducible injury model for EOM in mice is currently lacking, we assessed MuSC functional properties *ex vivo*. As MuSC activation requires coordinated changes in motility and interaction with the extracellular matrix (Webster *et al*, 2016), we examined MuSC migration using live-cell imaging. Individual MuSCs isolated from control and cachectic muscles were tracked over a six-hour period. EOM stem cells displayed higher motility than those in the TA at baseline (Figure 4B, C), consistent with previous reports describing their superior activation kinetics, regenerative capacity, and engraftment efficiency (Girolamo *et al*, 2024; Evano *et al*, 2020; Taglietti *et al*, 2023; Stuelsatz *et al*, 2015). While cachexia significantly impaired migration speed and displacement in both populations (Figure 4B, C), MuSCs from cachectic EOMs behaved similarly to steady state TA MuSCs and retained greater migratory capacity than cachectic TA MuSCs (Figure 4B, C), indicating functional resilience.

Given the tight link between MuSC migration and extracellular matrix (ECM) composition, and the known enrichment of ECM components typical of mesenchymal non-muscle cells in EOM stem cells (Girolamo *et al*, 2024), we examined matrisome-related gene expression in our scRNA-seq dataset. Cachexia led to downregulation of ECM-associated genes in MuSCs from both muscle groups; however, this reduction was markedly greater in TA MuSCs (Figure 4D). These findings suggest that disruption of ECM programs may contribute to impaired activation in cachexia-susceptible MuSCs.

We next assessed molecular regulators of activation and cell cycle entry. Analysis of Myod expression revealed that this myogenic determination factor was selectively expressed in TA MuSCs under control conditions, as previously reported (Girolamo *et al*, 2024), and was reduced during cachexia (Figure 4E). In contrast, MuSCs from EOMs expressed low levels of Myod at baseline that did not further decline in response to cachexia (Figure 4E), consistent with their distinct activation dynamics.

To directly evaluate proliferative capacity, we performed EdU incorporation assays to monitor cell cycle entry and early proliferation (Figure 4F). Under control conditions, EOM stem cells exhibited higher proliferative activity and delayed differentiation compared to TA MuSCs, as previously reported (Girolamo *et al*, 2024) (Figure 4G-left, H, Figure S4C-right). Cachexia induced a pronounced delay in first cell division in TA MuSCs, whereas EOM stem cells maintained comparable EdU incorporation at early time points (Figure 4G-left, H). At later time points, differences between populations diminished (Figure 4G-right, H; Figure S4C-left), indicating that cachexia primarily affects early activation kinetics rather than long-term proliferative capacity, in agreement with previous findings (Inaba *et al*, 2018).

Finally, analysis of the most variably expressed genes in our scRNA-seq on quiescent MuSC clusters identified divergent transcriptional programs under cachectic conditions. Cachectic EOM stem cells upregulated genes associated with mitochondrial function, oxidative metabolism (Ferrara *et al*, 2023; Kwak *et al*, 2022), myogenic competence and regeneration (Lv *et al*, 2022; Jiang *et al*, 2016), whereas cachectic TA MuSCs preferentially expressed genes linked to sarcopenia (Kadota *et al*, 2023; Neelakantan *et al*, 2019), cell cycle inhibition (Roschger & Cabrele, 2017), and redox imbalance (Neelakantan *et al*, 2019) (Figure S4D).

Together, these results demonstrate that intrinsic MuSC programs preserve activation, migration, and early proliferative capacity in resistant muscles during cancer cachexia.

### Cachexia induces MuSC-derived IGF signalling in resistant muscle

The preservation of MuSC function in EOMs prompted us to investigate whether MuSCs actively contribute to muscle homeostasis during cachexia through intercellular signalling. To address this, we integrated our sn- and scRNA-seq datasets and performed intercellular communication analysis across major muscle-resident cells using CellChat (Jin *et al*, 2025).

At steady state, FAPs from EOM exhibited stronger outgoing signalling compared with their TA counterparts (Figure 5A). During cachexia, most signalling interactions were globally reduced among muscle-resident populations. Notably, EOM stem cells displayed a selective increase in outgoing signalling strength, surpassing that observed in control EOMs and in cachectic TA muscles (Figure 5A). These results suggest that MuSCs in EOMs become a dominant signalling source during cachectic stress.

**Figure 5.**
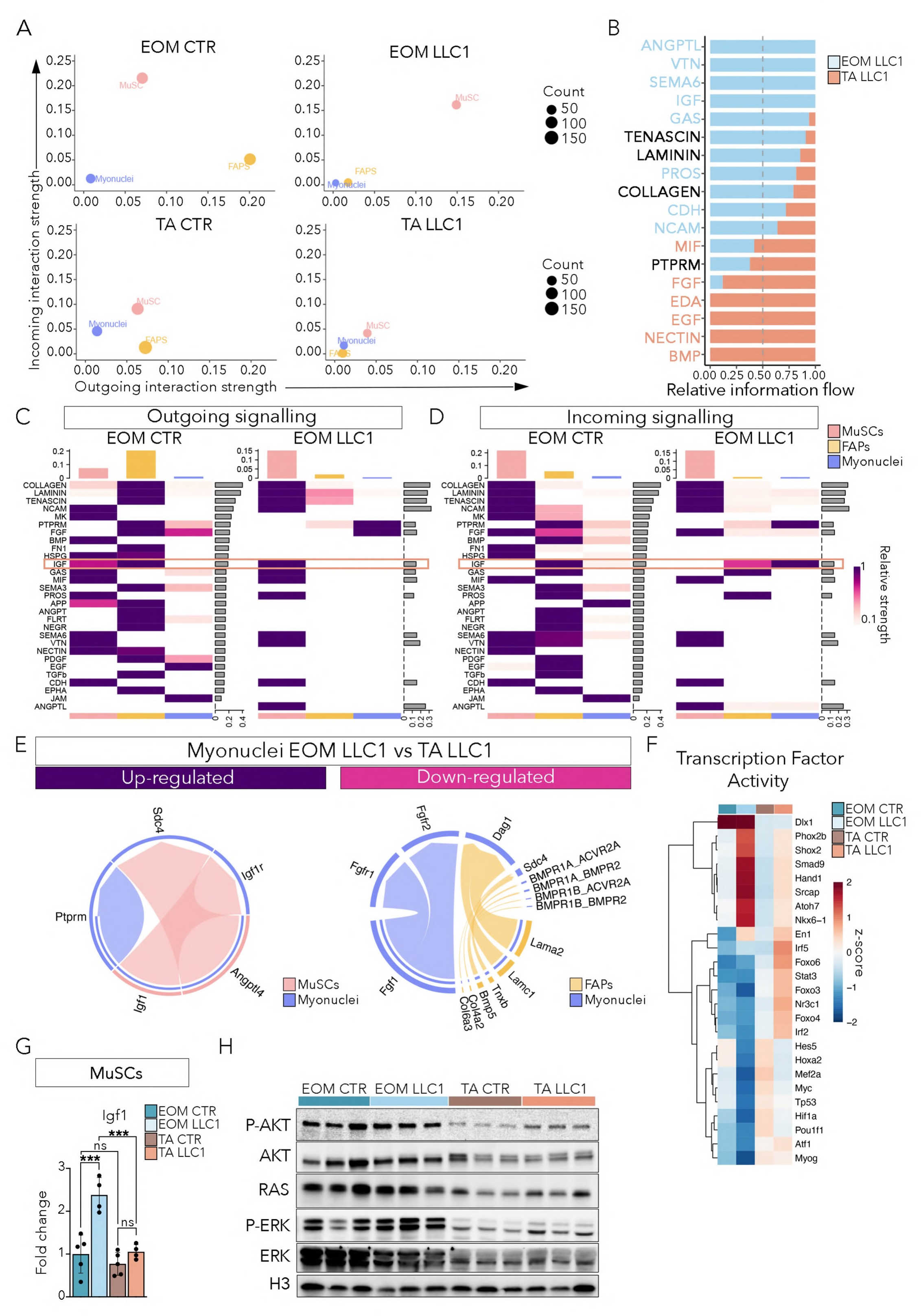
Cachexia induces a MuSC-derived IGF signalling niche in resistant muscle. **(A)** Scatter plot showing the incoming and outgoing signalling strength for each cell population by CellChat analysis. Dot size is proportional to the overall number of interactions in each population. Incoming signalling strength indicates the propensity of a given population to receive signals from others, whereas outgoing signalling strength represents its contribution as a sender within the network. **(B)** All significant signalling pathways were ranked based on differences in overall information flow within the inferred networks between cachectic EOM and TA. The top signalling pathways coloured light blue are more enriched in EOM, those in black are conserved in both conditions, while the bottom ones coloured light brown are more enriched in TA. **(C-D)** Heatmap representing outgoing (C) and incoming (D) signalling pathways in EOM from control and cachectic mice, separated per cell population. Heatmaps display the relative strength of a signalling pathway across cell populations (scaled by row). The coloured bar plot (Top) shows the total signalling strength of each cell group. The grey bar plot (right-side) shows the combined signalling strength of each pathway across cell populations. **(E)** Chord diagrams illustrating the identified ligand–receptor interactions up-regulated (left) and down-regulated (right) in myonuclei (as receiver cells) from EOM compared to TA during cachexia. **(F)** Inferred transcription factor activity in EOM and TA myonuclei from control and cachectic mice based on target gene expression using decoupleR. Bar colour represents row-scaled activity z-score. **(G)** RT-qPCR for *Igf1* gene, including all its isoforms, expressed as fold change. RNA was extracted immediately following MuSC isolation (control: n=15/muscle type; cachexia: n=12/muscle type). Every dot is a pool of 3 mice. **(H)** Western blot analysis of EOM and TA muscle proteins. H3 was used for normalisation of protein loading (n=3/group). Data are mean±s.d. One-way ANOVA test; ns, non-significant (P>0.05), ***P<0.001.

Comparative pathway analysis between EOM and TA muscles under cachexia revealed that EOMs preferentially engaged signalling pathways related to ECM organisation (Holmberg & Durbeej, 2013), cell adhesion (Loreti *et al*, 2024), and muscle maintenance (Loreti *et al*, 2024; Hung *et al*, 2024), including laminins (Holmberg & Durbeej, 2013), collagens (Urciuolo *et al*, 2013), cadherins (Hung *et al*, 2024), and NCAM (Capkovic *et al*, 2008) (Figure 5B). Importantly, IGF signalling was selectively enriched in cachectic EOMs. In contrast, cachectic TA muscles displayed enrichment of pathways associated with muscle wasting, including FGF (Refsgaard Holm *et al*, 2019) and EDA (Bilgic *et al*, 2023) signalling, in addition to compensatory BMP signalling (Sartori *et al*, 2021) (Figure 5B).

Pairwise comparisons across all experimental groups confirmed that several signalling pathways attenuated during cachexia were shared between EOM and TA muscles, including *Transforming Growth Factor β* (*TGFβ*) (Delaney *et al*, 2017), *Fibronectin Leucine-Rich Transmembrane Protei*n (*FLRT*) (Lacy *et al*, 1999), *Junctional Adhesion Molecule* (*JAM*) *(Powell & Wright, 2011)*, and *Amyloid Precursor Protein* (*APP*) (Akaaboune *et al*, 2000) (Figure S5A–B), all involved in ECM remodelling (Lacy *et al*, 1999), myoblast fusion (Powell & Wright, 2011), and muscle regeneration (Delaney *et al*, 2017; Akaaboune *et al*, 2000), suggesting that these processes represent core features of the disease. Notably, many of the pathways that became differentially regulated between EOM and TA during cachexia were already distinct between the two muscle types under physiological conditions (Figure 5B; Figure S5C).

Dissection of pathway contributions across cell populations revealed that, under control conditions, IGF signalling originated primarily from FAPs in EOMs (Figure 5C) and MuSCs in TA muscle (Figure S5D). During cachexia, however, IGF signalling was selectively maintained in EOMs and was driven predominantly by MuSCs, with signalling directed toward both myonuclei and FAPs (Figure 5C, D, Figure S5D-G).

Ligand-receptor analysis identified the *Igf1-Igf1r* axis as one of the most prominently upregulated interactions in cachectic EOM myonuclei compared with TA counterparts (Figure 5E, left). In contrast, among the interactions that were downregulated, *Bmp5*, together with its receptors, including Acvr2a, stood out for its known role in mediating muscle atrophy (Talbert & Guttridge, 2022) (Figure 5E, right). Consistent with these observations, inferred transcription factor activity analysis revealed enhanced activation of *FoxO* family members, *Stat3 (Lv & Ding, 2025)*, and *Myogenin* (Zhang *et al*, 2024) in TA myonuclei during cachexia, while these factors were downregulated in EOM myonuclei (Figure 5F). Conversely, EOM myonuclei selectively upregulated *Dlx1*, a transcription factor previously linked to attenuation of activin signalling (Chiba *et al*, 2003) (Figure 5F).

Experimental validation confirmed these predictions. RT-qPCR analysis showed that *Igf1* expression was selectively upregulated in EOM stem cells during cachexia (Figure 5G), whereas *Igf2* expression was consistently higher in EOM stem cells under both control and cachectic conditions (Figure S5H). Western blot analysis of whole muscle lysates further showed enhanced activation of downstream IGF signalling effectors in EOMs, including increased ERK1/2 phosphorylation (Figure 5H), likely contributing to enhanced muscle survival and resilience. Additionally, IGF-binding proteins were more abundantly expressed in EOMs than in TA muscles across conditions (Figure S5I), supporting sustained IGF pathway modulation.

Together, these findings identify MuSCs as a key source of IGF ligands during cancer cachexia and indicate that selective maintenance of MuSC-derived IGF signalling is a defining feature of the protected muscle state. This reframes MuSCs as a source of niche signals that may be harnessed to preserve vulnerable muscles under systemic catabolic stress.

### IGF signalling is required to maintain the protected muscle state during cancer cachexia

Based on our findings implicating IGF signalling in the protected muscle state, we next examined the functional relevance of this pathway. Although IGF1R expression was comparable between EOM and TA at the whole-muscle level across conditions (Figure S6A), it was transcriptionally upregulated in cachectic myonuclei from both muscles (Fig. S6B), suggesting increased reliance on IGF signalling during cachexia. To assess whether IGF signalling is required for muscle resistance to cancer cachexia, we pharmacologically inhibited IGF1 receptor (IGF1R) activity in cachectic mice using the small molecule inhibitor linsitinib (Lee *et al*, 2024). Cachectic mice were treated with linsitinib shortly before sacrifice, and EOMs were analysed for molecular and histological markers of atrophy (Figure 6A).

**Figure 6.**
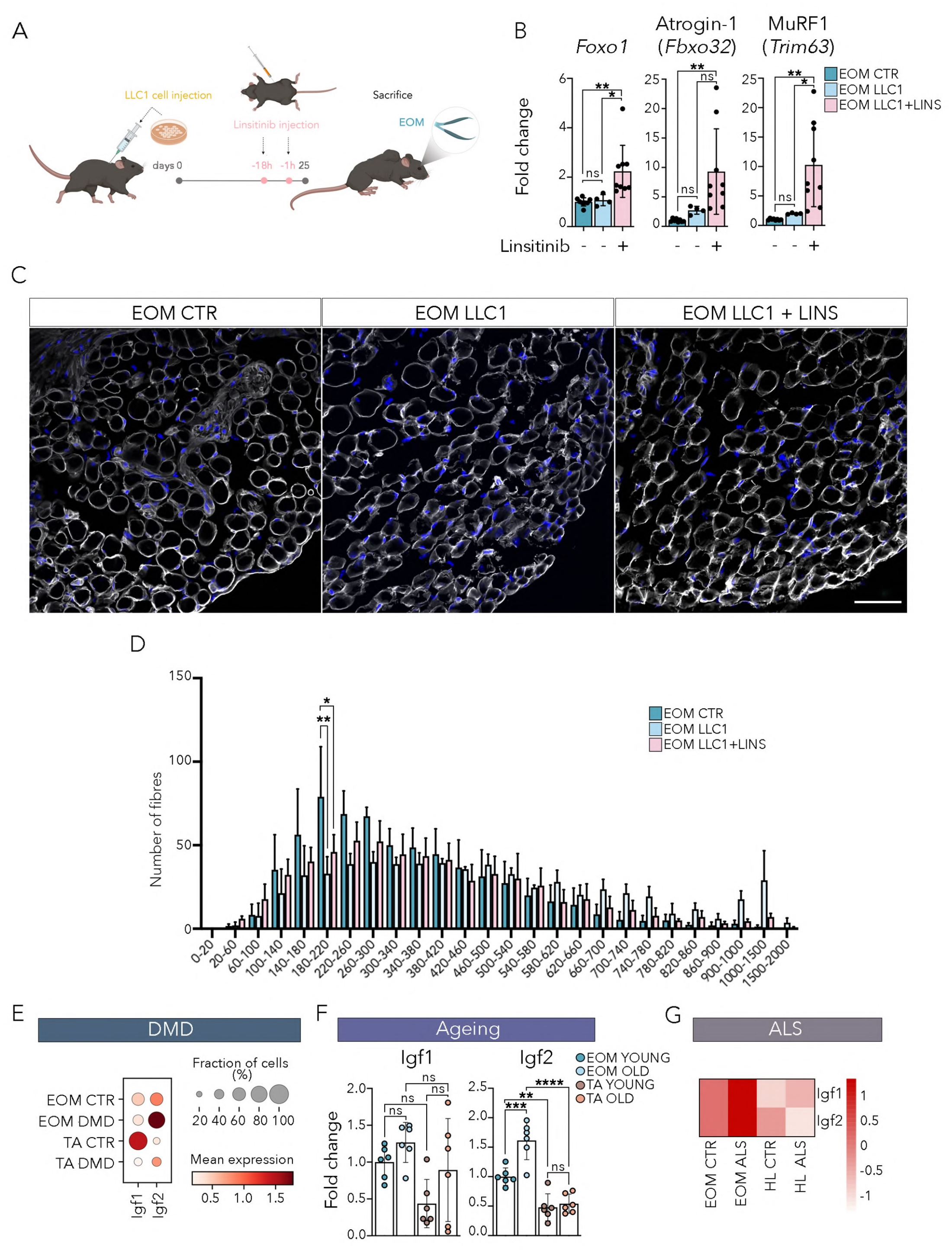
IGF signalling is required to maintain the protected muscle state during cachexia. **(A)** Schematic illustration of linsitinib administration during LLC1-tumour progression. Linsitinib was administered at 25 mg/kg by intraperitoneal injection 18 h and 1 h before sacrifice. EOMs were collected for further analysis. **(B)** Fold change quantification of *Foxo1*, Atrogin-1 (*Fbxo32*) and MuRF1 (*Trim63*) gene expression by RT-qPCR (EOM CTR: n=8; EOM LLC1: n=4; LLC1 + LINSITINIB: n=9). LINS, linsitinib. **(C)** Immunostaining for Laminin (white) and Hoechst (blue) on EOM cryosections from control, cachectic, and linsitinib-treated cachectic mice. Scale bar, 50µm. **(D)** Histogram representing cross-sectional area analysis of control and cachectic EOM muscles from linsitinib-treated and non-treated mice (EOM CTR: n=3; EOM LLC1: n=3; LLC1 + LINSITINIB: n=4). **(E)** Dot plot representing *Igf1* and *Igf2* relative expression in EOM and TA MuSCs from control and dystrophic rats. Dot colour indicates mean expression while dot size reflects percentage of cells expressing the individual gene. **(F)** RT-qPCR for *Igf1* and *Igf2* genes, expressed as fold change. RNA extraction was performed immediately following MuSCs isolation (n=9/group). Three out of six dots are a pool of 2 mice each. **(G)** Heatmap representing *Igf1* and *Igf2* gene expression in proliferating EOM and TA MuSCs isolated from control and ALS mice. The scale represents row-scaled z-score. Data are mean±s.d. One-way ANOVA test; ns, non-significant (P>0.05), *P<0.05, **P<0.01, ***P<0.001, ****P<0.0001

Inhibition of IGF1R signalling resulted in a robust induction of *Foxo1* and the atrogenes Atrogin-1 (*Fbxo32*) and MuRF1 (*Trim63*) in EOMs, activating a canonical atrophy program in a muscle group that is otherwise resistant to cachexia (Figure 6B). Consistent with this molecular response, histological analysis showed a reduction in myofibre cross-sectional area in linsitinib-treated cachectic EOMs compared with untreated cachectic controls (Figure 6C, D), despite the short duration of the treatment. Interestingly, in healthy mice, linsitinib administration increased *Foxo1*, Atrogin-1 and MuRF1 expression in TA but not in EOMs (Figure S6C), indicating that IGF1R signalling becomes critical specifically under cachectic stress, as a context-dependent safeguard of EOM integrity.

Finally, we asked whether this protective mechanism might also be employed by EOMs in other conditions associated with pathology in which they are characteristically spared, such as DMD (Kallestad *et al*, 2011), ALS (McLoon *et al*, 2014), and ageing (Kallestad *et al*, 2011). We analysed a published scRNA-seq dataset from dystrophic rats (Taglietti *et al*, 2023) after subsetting the MuSC compartment. In this context, *Igf2* expression was selectively enriched in EOM but not in TA MuSCs (Figure 6E). A similar pattern was observed in MuSCs isolated from aged mice, where *Igf2* expression was again preferentially maintained in EOM stem cells (Figure 6F). Moreover, in another scRNA-seq dataset on cultured MuSCs from an ALS model (Li *et al*, 2023), EOM stem cells upregulated both *Igf1* and *Igf2* (Figure 6G).

These findings show that IGF1R activity is required to maintain the suppressed atrogene state and preserved fibre size of EOMs during cachexia. Thus, disruption of this pathway is sufficient to partially unmask a cachexia-like atrophic response in an intrinsically resistant muscle. Moreover, they suggest that maintenance of the IGF axis may be a recurring feature of EOM resilience across distinct pathological contexts.

## DISCUSSION

Cancer cachexia is conventionally regarded as a systemic syndrome driven by tumour-associated inflammation and metabolic stress. Our findings add a second, therapeutically important dimension to this model: the outcome of cachexia also depends on whether resident muscle cells can buffer systemic catabolic pressure. Under the same tumour burden, vulnerable limb muscle undergoes catabolic remodelling whereas naturally resistant cranial muscle remains preserved. This divergence shows that muscle wasting is not simply imposed by systemic exposure but reflects the balance between circulating catabolic pressure and tissue-intrinsic resilience. This divergence indicates that muscle wasting is not an inevitable consequence of systemic exposure, but reflects a balance between circulating catabolic pressure and tissue-intrinsic resilience. From a translational perspective, resistant muscles therefore provide a discovery system for identifying mechanisms that could be induced in vulnerable muscles to prevent functional decline.

Much of the attention in the field has been on the myofibre, where atrogene induction, proteolytic flux, and fibre size have been the primary units of analysis in cachexia. Our results show that this picture is incomplete. In resistant muscle, myonuclei suppress atrogene expression and resist catabolic remodelling, but this is not a myofibre-autonomous phenomenon. Instead, protection is coupled to a distinct MuSC state that sustains mitochondrial function, autophagic-lysosomal capacity and activation competence under disease conditions. In limb muscles, these properties fail together. MuSCs from cachectic limb muscle are themselves metabolically compromised, consistent with stem cell dysfunction accompanying myofibre atrophy. We identified marked basal differences between EOM and TA muscles in the expression of Atrogin-1 and MuRF1, indicating that EOMs may have a higher threshold for activation of catabolic programs. This threshold difference appears to be established before disease onset and may explain their differential vulnerability during cachexia. The resistant muscle did not simply maintain fibre size: it showed a modest increase in cross-sectional area during cachexia, a phenomenon previously reported in dystrophic mice (Kuriki *et al*, 2024) and human pathological conditions (Rana *et al*, 2022). This response suggests that the protected state may include active anabolic compensation, potentially driven by MuSC-derived IGF1 and IGF2, rather than passive escape from catabolic signalling.

The difference between resistant and susceptible MuSCs resolves most clearly at the level of organelle state. EOM stem cells carry more mitochondria at baseline, maintain higher membrane potential, and retain a more fused network architecture, properties that are supported by active OPA1-dependent fusion. As cachexia sets in, mitochondrial fragmentation increases in both populations, but in TA MuSCs this is accompanied by selective loss of the active OPA1 isoform and a drop in membrane potential not replicated in EOM cells. The lysosomal compartment follows the same pattern, with EOM stem cells harbouring more lysosomes at baseline, maintaining autophagic flux under stress, and preserving autophagosome generation in conditions where TA MuSC autophagic capacity clearly fails. Lysosomes play a central role in maintaining cellular homeostasis by preventing the accumulation of damaged organelles and protein aggregates, and lysosome abundance and function are key determinants of stem cell quiescence and longevity (Kobayashi *et al*, 2019; Loeffler *et al*, 2019). These are not independent observations. Mitochondrial quality control depends on autophagic clearance, and lysosomal insufficiency directly constrains that process. Within this framework, EOM stem cells are not entirely spared from metabolic stress; rather, they undergo a measurable but limited metabolic decline that does not cross the threshold required to compromise cellular function. As a result, EOM MuSCs retain sufficient mitochondrial activity and lysosomal capacity to preserve functional competence. By contrast, TA MuSCs appear to operate closer to a critical functional limit even at baseline, leaving little reserve capacity. As systemic demands increase during cachexia, they are pushed beyond a threshold of organelle dysfunction, resulting in impaired activation and loss of cellular integrity.

Therefore, the data point to an integrated picture where EOM stem cells enter disease with greater organelle buffering capacity, with enough mitochondrial reserve and lysosomal throughput to absorb the cachectic insult without succumbing to dysfunction. TA MuSCs appear to operate closer to their threshold of dysfunction, leaving little margin when systemic demands increase.

The IGF axis connects these cellular findings to the myofibre phenotype. EOM stem cells selectively upregulate *Igf1* during cachexia, and *Igf2* expression is consistently higher in this population across conditions. CellChat analysis places MuSCs as the dominant predicted IGF ligand source within the EOM niche during cachexia, with signalling directed toward myonuclei and FAPs, in contrast to the FAP-dominated IGF output seen under control conditions. The functional relevance of this pathway was demonstrated by pharmacological IGF1R inhibition in cachectic animals, which drove atrogene induction and myofibre atrophy in a muscle that is otherwise protected. These findings suggest that systemic IGF1R blockade could compromise an endogenous muscle-protective niche signal, a consideration that may be relevant to the limited clinical performance of anti-IGF1R therapies in cancer patients. Notably, linsitinib did not induce EOM atrogene expression in healthy animals, indicating that IGF1R signalling becomes indispensable specifically under cachectic stress. Thus, this pathway appears to function as a context-dependent safeguard rather than a constitutive anabolic program.

The preservation of this axis in DMD, ALS and ageing, conditions associated with reduced systemic IGF signalling (Bian *et al*, 2020; Ahmadiharchegani *et al*, 2025; Steyn *et al*, 2012), raises the possibility that local, stem cell-derived IGF production compensates for diminished endocrine support. This may represent a recurring feature of EOM biology that becomes particularly important when anabolic demand is high. Consistent with this interpretation, enhanced IGF pathway activity is evident in published datasets from dystrophic rats and ALS mouse models, and is also recapitulated in ageing data generated in the present study.

Recent single-cell analysis of LLC hindlimb muscle identified a cachexia-associated satellite cell state enriched for inflammatory, stress-response and adhesion-defective programmes (Brown *et al*, 2026). Our findings are complementary but address the opposite side of the problem: rather than defining pathological MuSC states in vulnerable limb muscle, we identify the protective MuSC state maintained in naturally resistant muscle under systemic tumour burden. Thus, cachectic MuSC dysfunction is not uniform across muscles, but reflects the balance between inflammatory stress, organelle reserve, niche adhesion and local anabolic support.

These results reframe existing notions of cancer cachexia and tissue wasting. The question is not only what circulating signals drive atrophy, but whether the resident cells of a given muscle can buffer and counteract those signals. EOM stem cells do so through maintained organelle quality control and active local IGF production, whereas TA MuSCs under cachectic stress cannot. The consequence is not simply that EOMs are spared; rather, resistant muscles reveal the features of a protected cellular state: high lysosomal and mitochondrial reserve, preserved activation capacity, and a local anabolic signal directed outward toward the niche. The resilience of EOMs serves as a biological proof of concept that muscle mass and regenerative potential can be preserved despite high levels of circulating pro-inflammatory cytokines. Whether the organelle and IGF features of resistant MuSCs can be pharmacologically induced in vulnerable muscles is an open question, but the biology described here provides a mechanistic target set that is specific and testable. The therapeutic opportunity suggested by these findings is not broad systemic anabolic stimulation, but local restoration of protective niche signals in muscles that normally succumb to cachexia. Resistant muscles are therefore not simply exceptions to cachexia; they reveal an inducible logic of muscle protection. Defining how this organelle-resilient, IGF-supported niche state can be restored in vulnerable muscles may provide a route toward tissue-selective therapies for cancer-associated wasting.

## MATERIAL AND METHODS

### Animals

Animals were handled according to national and European Community guidelines, and the Institut Pasteur ethics committee approved the protocols (APAFIS#41051-202302204207082, APAFIS#28756-2020121713449344 and APAFIS #58745-2026011511011658). Male *Tg:Pax7-nGFP mice* (Sambasivan *et al*, 2009), aged 2–4 months, were maintained in a C57Bl/6NRj background and used for all experiments. For experiments on aged mice, animals of approximately 2 years of age were used.

### Cachexia mouse model

Lewis Lung Carcinoma Cells LL/2 (LLC1; ATCC 1642) were cultured in Dulbecco’s Modified Eagle’s Medium (DMEM) high glucose with sodium pyruvate, GlutaMAX™ supplemented (Gibco, Carlsbad, CA, USA, 10569010), 10% FBS (Gibco, 10437028), 1% Penicillin/Streptomycin (Gibco, 15140148). Male mice aged 8 to 12 weeks old were randomised into control or tumour-bearing groups. 2.5 × 10^6^ LLC1 cells (passage 5-10) resuspended in 250 µl PBS were subcutaneously injected, equally distant from EOM or hindlimb muscles, in the fat pad of the interscapular area. Control mice were injected with 250 µl of PBS 1X. Mice were weighed immediately following LLC1 injection and post-sacrifice, before and after tumour resection, to evaluate body weight loss. Only mice showing cachexia with body weight loss ranging between 5 and 25% were included in the study. To block IGF1R, 25 mg/kg linsitinib (MedChemExpress, HY-10191) resuspended in 1% DMSO, 40% PEG300, 5% Tween 20, 54% Saline solution, was administered through intraperitoneal injection in a volume of 250 µl 18 h and 1 h before sacrifice. Mice were euthanised 25 days post tumour cell injection.

### MuSC and FAP isolation and culture

Minced muscles were resuspended directly in Collagenase I (800 U/ml; Worthington CLS2, Serlabo, WOLS04177) in Muscle Dissociation Buffer (MuDB) composed of Nutrient mixture Ham F10 (Sigma-Aldrich, N6635), 10% Horse serum (Fisher Scientific, 11510516), supplemented with sodium bicarbonate in distilled water. Samples were incubated for 1.5 h at 37 °C in a water bath, gently pipetted, and subsequently supplemented with Dispase (2.2 U/ml; Fisher Scientific, 11510536). Samples were incubated in a water bath at 37°C for 30 min, before proceeding with mechanical dissociation through a 20G syringe (Fisher Scientific, 15361537). The cell suspension was then washed with 6 ml of MuDB and centrifuged for 10 min at 500 x g at 4°C. Pelleted cells were resuspended in 2% Horse serum MuDB, prior to cell sorting. MuSCs were gated based on GFP intensity. FAPs were isolated after antibody staining as Sca1+ (Biolegend, #108120), CD31-(Biolegend, #102516) CD45-(BD bioscience, #559864) cells. MuSCs isolated by FACS were plated onto Matrigel (Corning, 354234)-coated dishes and cultured in growth media [1:1 mix of Dulbecco’s modified Eagle’s medium (DMEM) and F12 (Fisher Scientific, 11524436), 20% FBS (ThermoFisher, 10270), 2% Ultroser (Sartorius, 15950-017), 1% Penicillin/Streptomycin (Sigma-Aldrich, P4333)] at 3% O_2_, 5% CO_2_, 37°C for the indicated time. Half the volume of medium was changed every other day. To assess proliferation, cells were pulsed with 10−6 M of EdU (ThermoFisher, C10640) in cell culture media for 2 h or 10^−7^ M of EdU overnight before fixation. To induce myogenic differentiation and fusion, adherent myoblasts were switched to differentiation medium (DMEM with 5% serum and 1% penicillin and streptomycin). Wells were processed for immunostaining, or RNA was collected with TRIzol.

### Metabolic analysis

For mitochondrial staining, cell pellets from EOM and TA muscle digests were incubated with 200nM of Deep Red MitoTracker (M22426, Life Technologies) and/or 1µM TMRE (tetramethylrhodamine, ethyl ester, T669, ThermoFisher) in MuDB without horse serum for 30 min at 37°C. 50nM LysoTracker DeepRed (L12492, ThermoFisher) was used to stain lysosomes in MuDB without horse serum for 45 min at 37°C. 500nM CellROX (Life Technologies, C10491) or 500nM MitoSOX (Invitrogen, M36007) were used in MuDB without horse serum for 30 min at 37°C to stain cellular and mitochondrial ROS, respectively. Cell pellets resuspended in staining solutions were then washed and resuspended with 2% MuDB. The analysis was performed on ARIA III flow cytometer. Mitochondrial DNA was extracted from freshly isolated MuSCs with QIAmp DNA kit (Qiagen, 56304). Copy number variation (CNV) assay targeting three stable mtDNA target genes not prone to deletions (mt-Nd1, mt-Tl1 and 16S) and nDNA gene (Rpl13) was used in this study for absolute quantification of mtDNA and nDNA, as previously described (Quiros *et al*, 2017). qPCR to assess mtDNA relative expression was performed with SYBR green master mix (Roche, 04913914001) in an Applied Biosciences machine. Data analysis was conducted using the geometric mean of the three mtDNA genes normalised to Rpl13 expression with the 2^-ΔΔCT^ method *(Livak & Schmittgen, 2001)*. Bafilomycin A (10 nM Sigma B1793) was added 12 h post-plating to the cells for 4 h at 37 °C, before fixation.

### RT-qPCR

RNA from *in vitro* myoblast cultures was extracted using a TRIzol-based kit (Zymo Research, R2061) and reverse transcribed using SuperScriptIII (Invitrogen, 18080093). For quiescent MuSCs, 50,000-70,000 freshly isolated cells were sorted by FACS into 2% horse serum MuDB, and centrifuged for 15 min at 600 x g. The cell pellet was lysed in RLT buffer and RNA was extracted according to the manufacturer’s instructions (RNeasy Micro Kit, Qiagen 74104). RNA was reverse transcribed with SuperScript III according to the manufacturer’s instructions (Invitrogen, 10368252). RT-qPCR was performed to assess relative mRNA expression with SYBR green master mix (Roche, 04913914001) in an Applied Biosystems real-time PCR system. Data analysis was performed using the 2^-ΔΔCT^ method *(Livak & Schmittgen, 2001)* and mRNA expression was normalised to Rpl13. The list of primers used is provided in Table S1. Results are expressed as fold change from averaged control values.

### Histology and Immunofluorescence

For immunostaining, cells were fixed with 4% paraformaldehyde (PFA, Electron Microscopy Sciences) in PBS for 10 min at RT, 12 h post-isolation. Cells were washed three times in PBS, permeabilised in 0.5% Triton X-100 (Merck, T8787) for 5 min at RT, washed again three times in PBS and blocked with 10% goat serum (Gibco™ 16210072). Primary antibodies were incubated overnight at 4°C in PBS with 3% goat serum. After three PBS washes, cells were incubated with secondary antibodies for 1 h at RT. EdU was detected after antibody staining if needed according to the manufacturer’s instructions (ThermoFisher, C10640). Nuclear labeling was performed by incubation with Hoechst 1:10000 (ThermoFisher, H1399), and whole-cell/cytoplasmic staining was performed with CellMask 1:5000 (Invitrogen H32720) for 10 min at RT. 96-well plates (Dutscher Dominique, 655090) were imaged on an Opera Phenix high-content microscope (Perkin Elmer) using a 20x objective or a 63x water/1.15 NA objective or a Zeiss Observer.Z1 microscope using a 20x objective. EdU detection was performed using the Click-iT® EdU Imaging Kit (ThermoFisher, C10338) following manufacturer protocol. For histology analysis, cryostat sections were stained with Hematoxylin/Eosin (H&E) (Sigma, H9627, 230251), according to classical methods *(Dubowitz, 1974)*. Briefly, cross-sections were fixed in 4% formaldehyde at room temperature for 15 min and stained with H&E. For myofibre area measurement, muscles were dissected and fixed for 6 h in 1% PFA with 0.1% Triton X-100 in PBS, then washed extensively with PBS before overnight incubation in 20% sucrose in PBS and OCT embedding. Samples were frozen in liquid nitrogen-cooled isopentane. Fifteen-micron transverse cryosections were immunostained as previously described (Comai *et al*, 2020) and images were acquired using a Spinning Disk Andor BC43 microscope. Antibodies used in this study are listed in the Key Resources Table.

### Image analysis

Immunostained MuSCs grown on 96-well plates were imaged using Opera Phenix high-content microscope and analysed using Harmony software and a semi-automated pipeline. Nuclei were detected based on Hoechst signal, and cytoplasm was detected using CellMask Blue to segment single cells. Mean intensity of fluorescence and cell area were automatically quantified based on nuclear and cytoplasmic markers. The number of nuclei positive for a specific nuclear marker was scored on a manually defined threshold. For cells grown on Lab-Tek eight-well plates, images were automatically quantified in Fiji (Schindelin *et al*, 2012). Myofibre area was determined using Cellpose to automatically segment myofibres within EOM and TA muscles. Briefly, single-channel laminin fluorescence images were analysed with Cellpose using trained machine learning algorithms. Labeled images resulting from Cellpose segmentation were fed to the ImageJ plugin ImageJ Roi Converter to measure cell area. Mitochondrial morphological properties were assessed using antibody against TOMM40 as previously described (Cretin *et al*, 2021). For 3D reconstruction of mitochondria, lysosomes, and autophagosomes, all images were batch-processed using a unified analysis pipeline. Imaris (v.10.2.0) software (Oxford Instruments) was used to generate surfaces and spots via the Find Surfaces and Find Spots functions, and to quantify their spatial relationships using the surface–spot distance module. The threshold defining mitochondria–autophagosome contact was manually optimised and set to 0.1 µm, allowing identification of autophagosomes overlapping with mitochondrial structures. Mitochondrial network architecture was analysed in Imaris by quantifying the volume of each individual mitochondrial network. The resulting volumes were then grouped into arbitrarily defined intervals to segment and compare distinct classes of mitochondrial networks. Figures were assembled in Adobe Photoshop (Adobe Systems).

### Time-lapse microscopy

MuSCs were plated on 96-well plates of TC-Treated Black µCLEAR plates (Greiner Bio-One 655090) and cultured in growth media. The plate was incubated at 37°C in 5% CO_2_ and 3% O_2_ before live imaging. After 16 h *in vitro*, EOM and TA cells were imaged every hour for 6 h using an Opera Phenix high-content microscope with 20x Water/1.15 NA objective. Individual cells were tracked. Widefield live-imaging data from *ex vivo* MuSCs were converted to 8-bit TIFF with Fiji. Tracking of MuSCs was performed using the Manual Tracking feature of the TrackMate plug-in in Fiji.

### Western blot

Freeze-dried muscles were pulverised using a mortar and pestle chilled with dry ice. Approximately 50 mg of samples were homogenised in 0.1 ml of RIPA buffer (150 mM NaCl, 50 mM Tris pH8, 1 mM EDTA, 1% Triton X-100 (Sigma, T8787), 0.5% sodium deoxycholate, 0.1% SDS supplemented with 1X protease (Sigma, S8820) and phosphatase inhibitor cocktail (Roche, 4906845001)) and kept on ice for 30 min. The homogenate was then centrifuged for 10 min at 3000 x g, 4°C. Protein concentration was determined by Bradford assay (Bio-Rad, 5000205) using a BSA standard curve. Absorbance was measured at 595 nm by using an Infinite M2000 microplate reader (Tecan). Equal amounts of protein were reconstituted in 4x Laemmli Sample Buffer (Bio-Rad, 1610747) and heated at 95°C for 7 min. Five μg of protein extract were run on 4%–15% polyacrylamide gels (Mini Protein TGX Stain-Free gels, Bio-Rad) and transferred to PVDF (Bio-Rad, 1704156) membranes using the TransBlot® Turbo™ Transfer system (Bio-Rad). For MuSCs, freshly isolated cells were resuspended in RIPA buffer at 2000 cells/µl and kept on ice for 30 min. The lysate was centrifuged for 10 min at 3000 x g, and 5000 cell equivalents were reconstituted in 4x Laemmli Sample Buffer and heated at 95°C for 7 min before loading on 4%–15% polyacrylamide gels and blotting on a PVDF membrane. The membrane was blocked with 5% milk or BSA (PAN-Biotech, P06-1391100) in Tris-buffered saline 0.2% Tween (Sigma, P9416) (TBS-T) for 1 h at room temperature and probed with specific primary antibodies overnight at 4°C. After three washes in TBS-T, the membrane was incubated with HRP-conjugated secondary antibodies and revealed by chemiluminescence (Clarity Max Bio-Rad, 1705062) or fluorescence (Bio-Rad, Chemidoc MP) and detected using the ChemiDoc® Gel Imaging System. Densitometric analysis of the immunoblots was performed using Image Lab Software v.6.1.0 (Bio-Rad).

### scRNA-seq and snRNA-seq data generation

For scRNA-seq, quiescent MuSCs from control and tumour-bearing *Tg:Pax7-nGFP* mice were isolated using a BD FACSAria III based on GFP fluorescence and cell viability. Nuclei were extracted from C57Bl/6J mice (Janvier Labs) and sorted by FACS as previously described for snRNA-seq (Santos *et al*, 2021). Live MuSCs and nuclei were manually counted using a hemocytometer and processed. Single-cell and single-nuclei RNA-sequencing libraries were prepared using the Chromium Next GEM Single Cell 3’ GEM, Library & Gel Bead Kit v3.1, (10X Genomics, PN1000128), according to the manufacturer’s guidelines. Chromium microfluidic chips were loaded targeting a recovery of approximately 10,000 cells or nuclei, for scRNA-seq and snRNA-seq, respectively. cDNA libraries were sequenced in a NextSeq 500 system (Illumina) with High Output v2.5 (75 cycles) kits following the manufacturer’s instructions. Raw reads were aligned to the mouse genome mm10 and count matrices were subsequently generated using the 10X Genomics Cell Ranger pipeline.

### Quality control, dimensionality reduction and data exploration

scRNA-seq and snRNA-seq datasets were processed using Seurat-V4.3.0 (https://satijalab.org/seurat/). Cells with fewer than 500 transcripts, fewer than 400 features and more than 6% mitochondrial genes were discarded. Nuclei with fewer than 400 transcripts, fewer than 250 features and more than 10% mitochondrial genes were discarded. Dimensionality reduction and UMAPs were generated by following the standard Seurat workflow. Differentially expressed genes were determined using the Seurat ‘FindAllMarkers’ function with default parameters and used to manually annotate clusters based on enriched gene expression. Volcano plots were generated using the R package ‘EnhancedVolcano’, setting a *P* value cutoff < 0.05 and a log2 fold change > 0.5. Quantification and visualisation of metabolic activity in MuSCs at the single-cell level was achieved through use of the scMetabolism R package (Wu *et al*, 2022). Inference of transcription factor activity was performed on the myonuclei populations using the R package decoupleR (2.14.0), following the standard guidelines.

### Gene ontology analysis

Gene ontology analyses were performed on the differentially expressed genes (obtained from the Seurat “FindAllMarkers” function). Upregulated and downregulated genes were analysed using genes with absolute log2 fold change > 0.25 and FDR values < 0.05 as input for gene ontology (GO) analysis using DAVID. The list of GO terms ‘Biological Processes’ was used independently to identify common and unique pathways involved in each dataset. Only the pathways with *P* value < 0.05 were displayed in circular plots of representative GOs using the GOcircle function from the GOplot R package.

### Single-cell analysis of MuSCs from dystrophic rats and ALS mice

Data from a previously published work were downloaded from GEO (GSE205629) (Taglietti *et al*, 2023) and processed as previously described (Girolamo *et al*, 2024). Data were analysed using Scanpy (version 1.9.1) using default parameters. Pax7-expressing MuSCs were subset from wild-type and dystrophic EOMs and TA muscles, and were used to generate the dot plot where dot colour represents the magnitude of the fold change and the dot size represents the proportion of cells in which the gene is expressed. For the analysis in ALS model mice (Li *et al*, 2023), bulk RNA-seq count matrices for EOM and hindlimb samples cultured in growth medium were downloaded from GEO (GSE249484) and used to plot the levels of Igf1 and Igf2 as a heatmap.

### Cell-cell communication analysis

Ligand-receptor analysis and visualization were performed using CellChat v2.1.0 (github.com/ jinworks /CellChat) (Jin *et al*, 2025). For this analysis, the MuSC, FAP, and Myonuclei clusters from the single nuclei dataset were subset and merged with the single cell RNA-seq to create an integrated dataset. Briefly, the raw count matrices were merged, normalised (SCTtransform) and clustered using Seurat. One CellChat object was created for each condition and subsequent pairwise comparative analyses were performed using the recommended parameters (Jin *et al*, 2025).

## Data analysis and statistics

Data analysis, statistics and visualisations were performed using Prism (Graphpad Software), or using R and the package ggplot2. Unless otherwise specified, data are presented as mean ± standard deviation (SD), and “n” denotes the number of independent biological replicates. Comparisons between two groups were performed using a two-tailed Student’s *t*-test. For comparisons involving three or more groups, one-way or two-way ANOVA test was used. A *P* value < 0.05 was considered statistically significant. Randomisation and blinding were applied during sample allocation and data analysis when applicable. Details of the statistical tests used for individual experiments are provided in the corresponding figure legends.

## Data availability

Bulk RNA sequencing on MuSCs derived from ALS mice (GSE249484) and single-cell RNA sequencing data on dystrophic rats (GSE205629) were acquired from public databases. This study did not generate new unique codes. scRNA-seq and snRNA-seq data generated during this study have been deposited in the Gene Expression Omnibus (GEO). Accession links are available in the Key Resource Table. Any additional information required for reanalysing the data in this article can be requested upon contact. Further information and requests for resources and reagents should be directed to and will be fulfilled by the Lead contact, Shahragim Tajbakhsh.

## Acknowledgements

We acknowledge funding support from the Institut Pasteur, Agence Nationale de la Recherche (Laboratoire d’Excellence Revive, Investissement d’Avenir; ANR-10-LABX-73 to ST), European Research Council (Advanced Research Grant #101055234 to ST), and the Centre National de la Recherche Scientifique. This work was supported by the Fondation ARC pour la recherche sur le cancer grant to ST (PGA1 RF20190208619) and postdoctoral fellowships awarded to MM (#ARCPOST-DOC2025010009305) and DDG (PDF20171206741). We gratefully acknowledge the Cytometry Platform at Institut Pasteur (C2RT, Institut Pasteur). We thank Marwan Sharawy for contributions to this study.

## Author informations

These authors contributed equally: Daniela Di Girolamo, Shahragim Tajbakhsh.

## Contributions

**Melania Murolo**: Conceptualization, Methodology, Validation, Formal analysis, Investigation, Resources, Data curation, Writing – original draft preparation, Writing – review and editing, Visualization. **Patrícia Duarte**: Software, Validation, Formal analysis, Investigation, Data curation, Writing – review and editing, Visualization. **Priscilla Thomas Lopes**: Software, Formal analysis, Investigation, Writing – review and editing. **Lucia Acampora**: Investigation, Writing – review and editing. **Vincent Laville**: Software, Formal analysis, Writing – review and editing. **Matthieu Dos Santos**: Investigation, Writing – review and editing. **Glenda Comai**: Investigation, Writing – review and editing. **Daniela Di Girolamo**: Conceptualization, Methodology, Validation, Formal analysis, Investigation, Resources, Data curation, Writing – review and editing, Supervision. **Shahragim Tajbakhsh**: Conceptualization, Methodology, Resources, Writing – review and editing, Supervision, Project administration, Funding acquisition.

## Corresponding authors

Correspondence to Daniela Di Girolamo, Shahragim Tajbakhsh.

## Ethics declarations

The authors declare no competing interests.

## Supplementary Informations

Fig. S1 to S6

Key Resource Table

Tables S1

