## Supplementary Figures for "A stem cell-derived IGF niche program protects muscles from cancer cachexia"

#### Supplementary Informations

Figure S1-S6

Key Resource Table

Table S1

### Figure S1

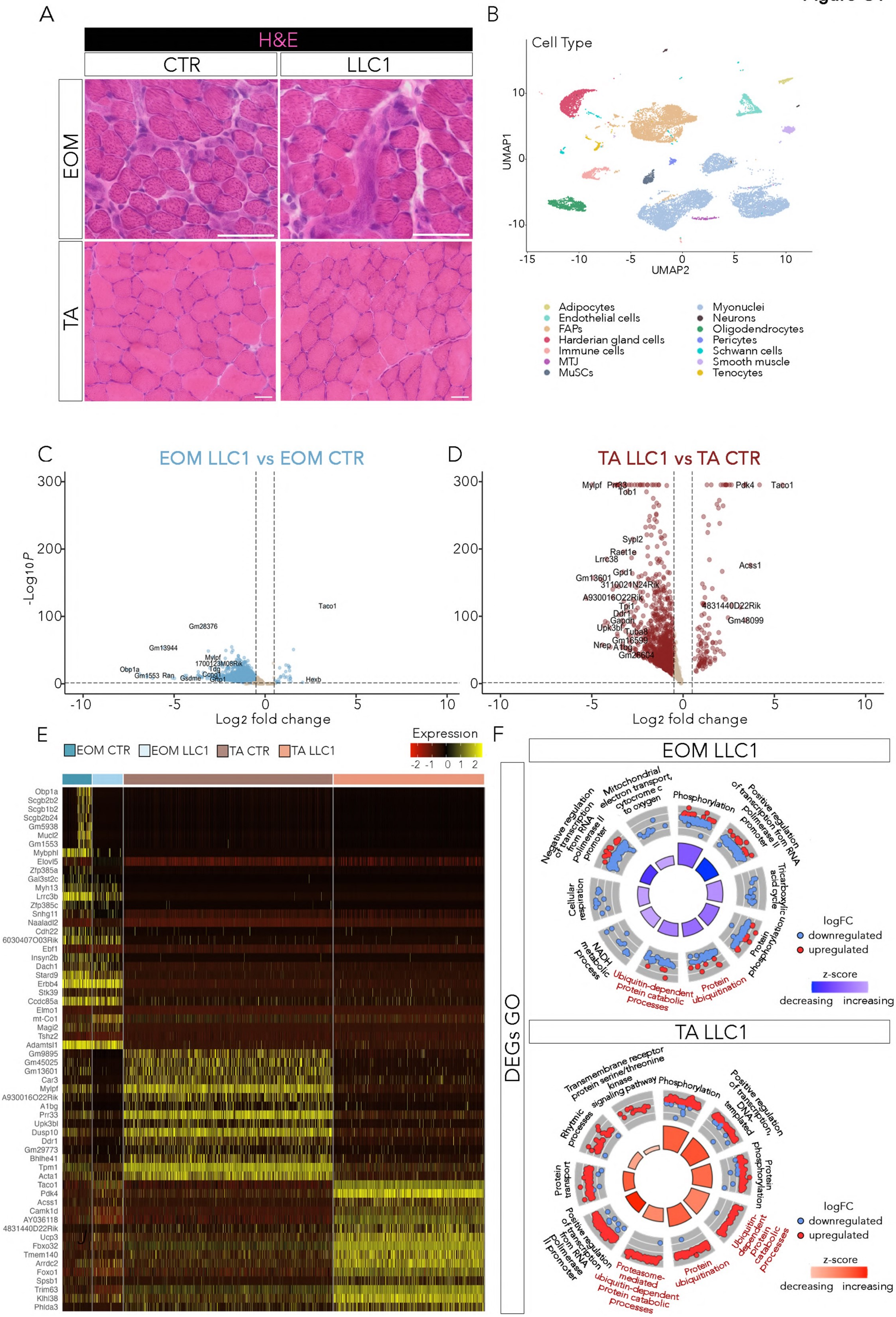

A
H&E
CTR
LLC1
EOM
TA
B
Cell Type
UMAP1
10
0
-10
-15
-10
-5
0
5
10
UMAP2
Adipocytes
Endothelial cells
FAPs
Harderian gland cells
Immune cells
MTJ
MuSCs
Myonuclei
Neurons
Oligodendrocytes
Pericytes
Schwann cells
Smooth muscle
Tenocytes
C
EOM LLC1 vs EOM CTR
-Log10 P
300
200
100
0
Taco1
Gm28376
Gm13944
Mylpf
1700123M08Rik
Obp1a
Tdg
Gm1553
Ran
Ccng1
Gsdme
Gftp1
Hexb
-10
-5
0
5
10
Log2 fold change
D
TA LLC1 vs TA CTR
300
200
100
0
Mylpf
Prr33
Tob1
Pdk4
Taco1
Sypl2
Raet1e
Lrrc38
Acss1
Gpd1
Gm13601
3110021N24Rik
A930016O22Rik
Tpi1
4831440D22Rik
Ddr1
Gapdh
Gm48099
Upk3bl
Tuba8
Gm16599
Nrep
A1bg
Gm26604
-10
-5
0
5
10
Log2 fold change
E
EOM CTR
EOM LLC1
TA CTR
TA LLC1
Expression
-2 -1 0 1 2
Obp1a
Scgb2b2
Scgb1b2
Scgb2b24
Gm5938
Mucl2
Gm1553
Mybphl
Elovl5
Zfp385a
Gal3st2c
Myh13
Lrrc3b
Zfp385c
Snhg11
Naaladl2
Cdh22
6030407O03Rik
Ebf1
Insyn2b
Dach1
Stard9
Erbb4
Stk39
Ccdc85a
Elmo1
mt-Co1
Magi2
Tshz2
Adamtsl1
Gm9895
Gm45025
Gm13601
Car3
Mylpf
A930016O22Rik
A1bg
Prr33
Upk3bl
Dusp10
Ddr1
Gm29773
Bhlhe41
Tpm1
Acta1
Taco1
Pdk4
Acss1
Camk1d
AY036118
4831440D22Rik
Ucp3
Fbxo32
Tmem140
Arrdc2
Foxo1
Spsb1
Trim63
Klhl38
Phlda3
F
DEGs GO
EOM LLC1
Phosphorylation
Positive regulation of transcription from RNA polimerase II promoter
Tricarboxylic acid cycle
Protein phosphorylation
Protein ubiquitination
Ubiquitin-dependent protein catabolic processes
NADH metabolic process
Cellular respiration
Negative regulation of transcription from RNA polimerase II promoter
Mitochondrial electron transport, cytocrome c to oxygen
logFC
downregulated
upregulated
z-score
decreasing increasing
TA LLC1
Phosphorylation
Positive regulation of transcription, DNA-templated
Protein phosphorylation
Ubiquitin-dependent protein catabolic processes
Protein ubiquitination
Proteasome-mediated ubiquitin-dependent protein catabolic processes
Positive regulation of transcription from RNA polimerase II promoter
Protein transport
Rhytmic processes
Transmembrane receptor protein serine/threonine kinase signaling pathway
logFC
downregulated
upregulated
z-score
decreasing increasing

**Figure S1. Differential transcriptional remodeling of EOM and TA myonuclei during cancer cachexia.**

**(A)** H&E staining on EOM and TA cryosections from control and tumour-bearing mice. Scale bar 50µm.

**(B)** UMAP representation of muscle populations identified in our snRNA-seq dataset.

**(C-D)** Volcano plot displaying the distribution of genes based on $Log_2$ fold change and statistical significance in EOM (C) and TA (D) myonuclei from cachectic mice versus their control counterparts. Each point represents a single gene, with those significantly up-regulated shown on the right and significantly down-regulated on the left. The y-axis indicates the $-log_{10}$(*P* value), highlighting genes with the strongest differential expression. Dashed lines denote the thresholds for statistical significance and fold-change cutoffs.

**(E)** Heatmap from snRNA-seq dataset representing the most differentially expressed genes from control and cachectic EOM and TA myonuclei.

**(F)** GOCircle visualisation of ten of the most relevant GO functional categories in EOM (upper panel) and TA (lower panel) myonuclei from tumour-bearing mice. The outer circle shows Log2 fold change (FC) of genes in each category; height of the inner bar plot indicates significance level of the GO term (*P* value), and colour represents the z-score.

### Figure S2

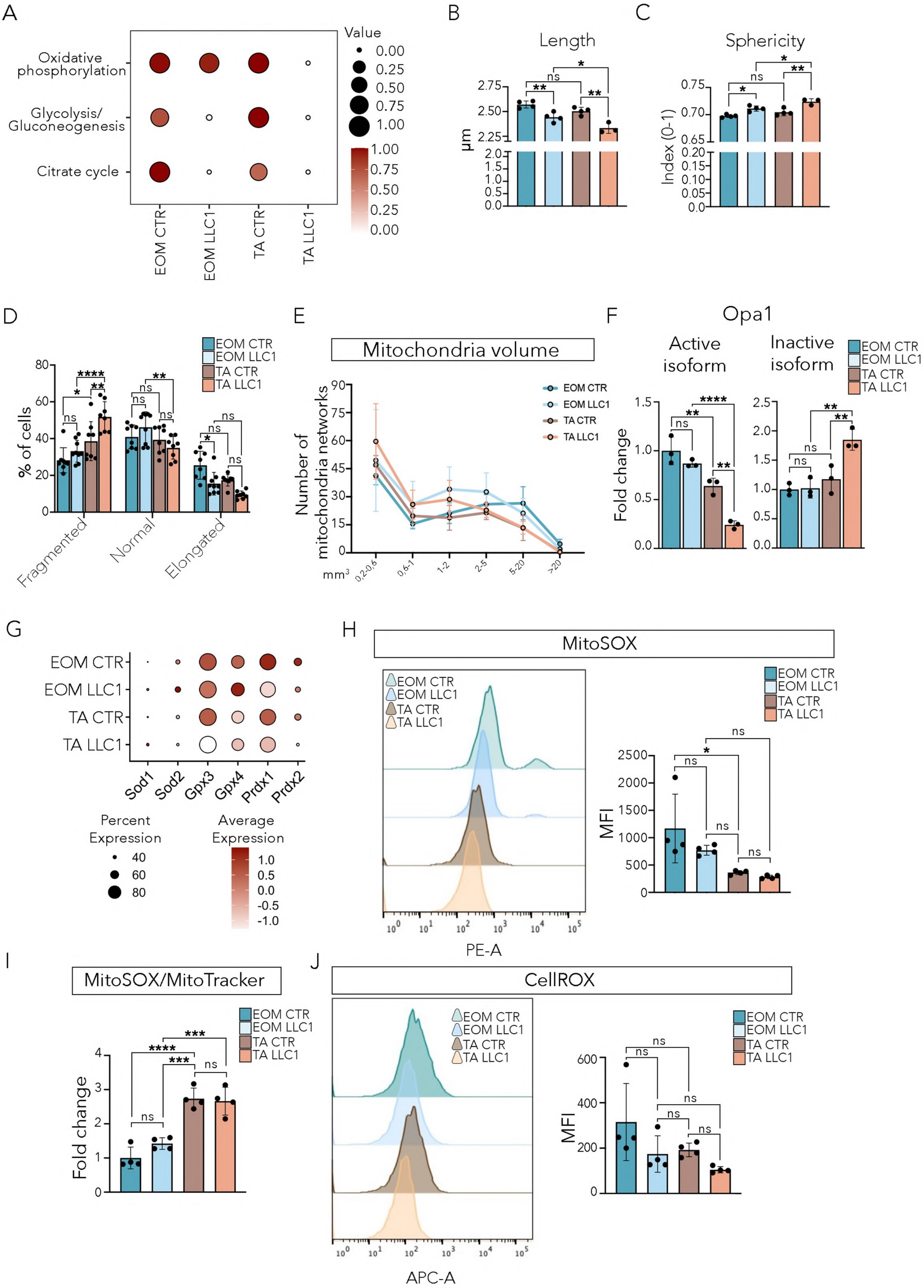

A
Oxidative phosphorylation
Glycolysis/Gluconeogenesis
Citrate cycle
EOM CTR
EOM LLC1
TA CTR
TA LLC1
Value
0.00
0.25
0.50
0.75
1.00
1.00
0.75
0.50
0.25
0.00
B
Length
µm
2.75
2.50
2.25
2.0
1.5
1.0
0.5
0.0
ns
**
*
**
C
Sphericity
Index (0-1)
0.75
0.70
0.65
0.20
0.15
0.10
0.05
0.0
ns
*
*
**
D
% of cells
80
60
40
20
0
Fragmented
Normal
Elongated
EOM CTR
EOM LLC1
TA CTR
TA LLC1
ns
*
****
**
ns
ns
**
ns
*
ns
ns
ns
E
Mitochondria volume
Number of mitochondria networks
90
75
60
45
30
15
0
$mm^3$
0,2-0,6
0,6-1
1-2
2-5
5-20
>20
EOM CTR
EOM LLC1
TA CTR
TA LLC1
F
Opa1
Active isoform
Inactive isoform
Fold change
1.5
1.0
0.5
0.0
ns
**
****
**
2.5
2.0
1.5
1.0
0.5
0.0
ns
ns
**
**
EOM CTR
EOM LLC1
TA CTR
TA LLC1
G
EOM CTR
EOM LLC1
TA CTR
TA LLC1
Sod1
Sod2
Gpx3
Gpx4
Prdx1
Prdx2
Percent Expression
40
60
80
Average Expression
1.0
0.5
0.0
-0.5
-1.0
H
MitoSOX
EOM CTR
EOM LLC1
TA CTR
TA LLC1
$10^0$
$10^1$
$10^2$
$10^3$
$10^4$
$10^5$
PE-A
MFI
2500
2000
1500
1000
500
0
ns
*
ns
ns
ns
EOM CTR
EOM LLC1
TA CTR
TA LLC1
I
MitoSOX/MitoTracker
Fold change
4
3
2
1
0
ns
****
***
***
ns
EOM CTR
EOM LLC1
TA CTR
TA LLC1
J
CellROX
EOM CTR
EOM LLC1
TA CTR
TA LLC1
$10^0$
$10^1$
$10^2$
$10^3$
$10^4$
$10^5$
APC-A
MFI
600
400
200
0
ns
ns
ns
ns
ns
EOM CTR
EOM LLC1
TA CTR
TA LLC1

**Figure S2. Mitochondrial and ROS changes during cachexia.**

**(A)** Dot plot showing the relative activity of key metabolic pathways inferred by scMetabolism for each cell population. Dot size reflects the proportion of cells exhibiting pathway activity, whereas dot colour indicates the aggregated pathway score.

**(B-C)** Mitochondrial length (B) and sphericity (C) assessed by automated image analysis using antibody against TOMM40 as in Figure 2H (EOM CTR: n=4; EOM LLC1: n=4; TA CTR: n=4; TA LLC1: n=3).

**(D)** Histogram illustrating the percentage of cells with “elongated”, “normal” and “fragmented” mitochondria, analysed using machine learning algorithms (EOM CTR: n=8; EOM LLC1: n=9; TA CTR: n=8; TA LLC1: n=8).

**(E)** Mitochondrial volume distribution shown as number of mitochondrial networks per volume intervals indicated on x axis (control: n=4/muscle type; cachexia: n=5/muscle type).

**(F)** Densitometric quantification of long/upper (active isoform) and cleaved/lower (inactive isoform) bands of OPA1 shown in Figure 2J, expressed as fold change (n=12/group; every band corresponds to a pool of 4 mice).

**(G)** Dot plot visualisation of antioxidant genes in our scRNA-seq dataset. Dot colour represents the average expression, while dot size reflects the percentage of MuSC population expressing the analysed genes.

**(H)** Histogram (left) and quantification (right) of MitoSOX staining performed on freshly isolated MuSCs from control and cachectic EOM and TA, by flow cytometry (n=4/group). MFI, mean fluorescence intensity.

**(I)** Quantification of MitoSOX normalised to MitoTracker signal, to measure ROS production per mitochondrial mass, expressed as fold change (n=4/group).

**(J)** Histogram (left) and quantification (right) representing CellROX staining performed on freshly isolated MuSCs from control and cachectic EOM and TA (n=4/group). MFI, mean fluorescence intensity.

Data are mean±s.d. One-way ANOVA test; ns, non-significant ($P>0.05$), *$P<0.05$, **$P<0.01$, ***$P<0.001$, ****$P<0.0001$.

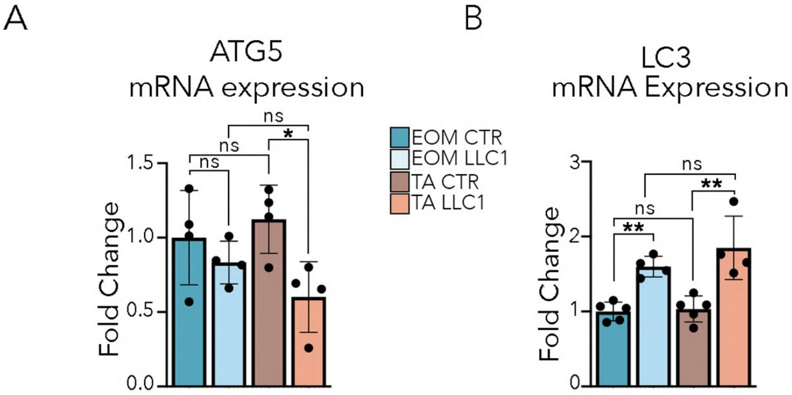

**Figure S3. Altered regulation of autophagic machinery in EOM and TA MuSCs from cachectic mice.**

**(A)** RT-qPCR for Atg5 gene expressed as fold change. RNA extraction was performed immediately following MuSC isolation (n=4/group).

**(B)** RT-qPCR for Map1lc3b gene (LC3), expressed as fold change (control: n=4/muscle type; cachexia: n=5/muscle type).

Data are mean±s.d. One-way ANOVA test; ns, non-significant ($P>0.05$), *$P<0.05$, **$P<0.01$.

### Figure S4

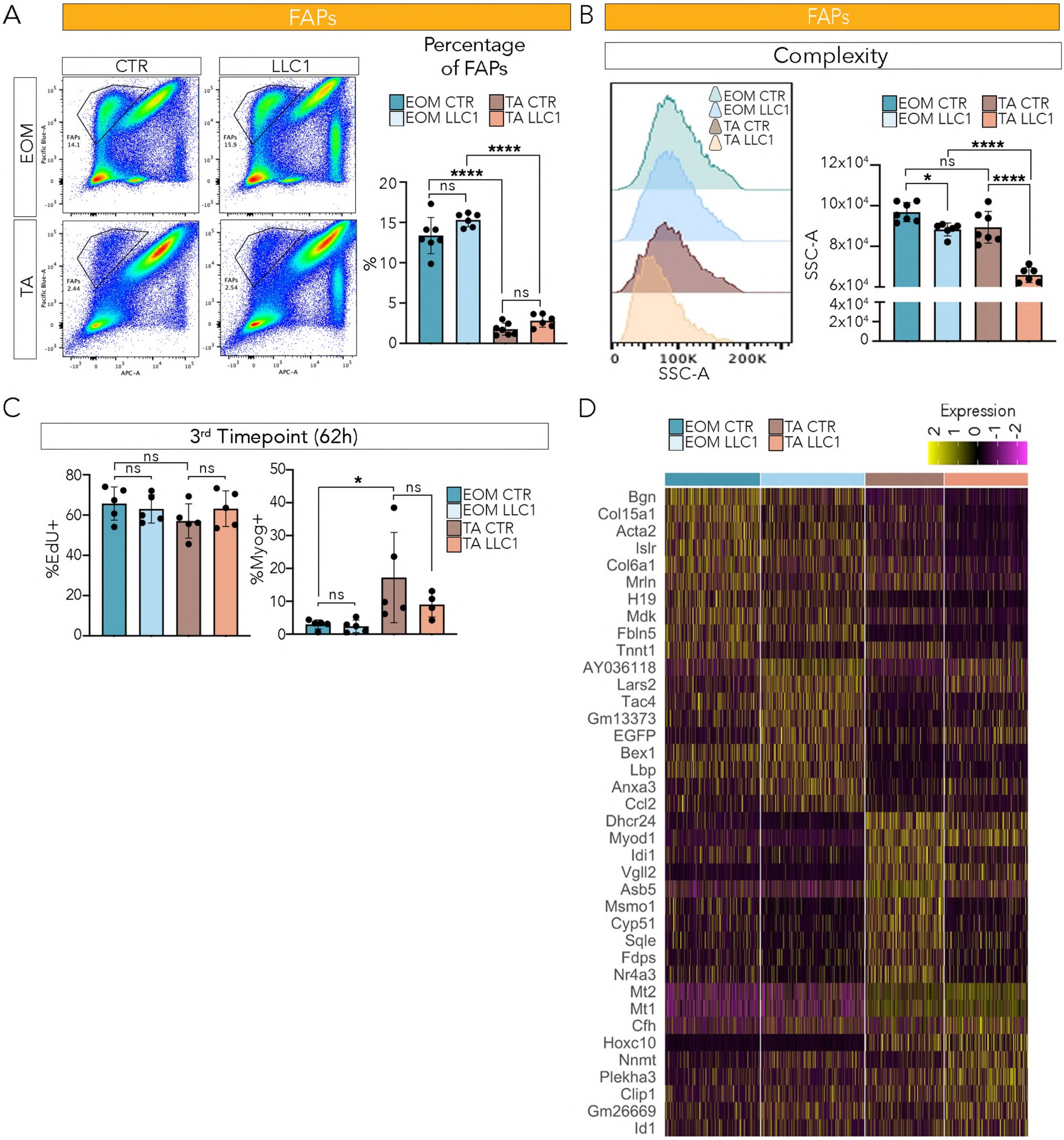

A
FAPs
CTR
LLC1
EOM
TA
Pacific Blue-A
APC-A
FAPs 14.1
FAPs 15.9
FAPs 2.44
FAPs 2.54
Percentage of FAPs
EOM CTR
EOM LLC1
TA CTR
TA LLC1
%
20
15
10
5
0
ns
****
****
ns
B
FAPs
Complexity
EOM CTR
EOM LLC1
TA CTR
TA LLC1
0
100K
200K
SSC-A
EOM CTR
EOM LLC1
TA CTR
TA LLC1
SSC-A
$12x10^4$
$10x10^4$
$8x10^4$
$6x10^4$
$4x10^4$
$2x10^4$
0
*
ns
****
****
C
$3^{rd}$ Timepoint (62h)
%EdU+
80
60
40
20
0
ns
ns
ns
%Myog+
50
40
30
20
10
0
ns
*
ns
EOM CTR
EOM LLC1
TA CTR
TA LLC1
D
EOM CTR
EOM LLC1
TA CTR
TA LLC1
Expression
2
1
0
-1
-2
Bgn
Col15a1
Acta2
Islr
Col6a1
Mrln
H19
Mdk
Fbln5
Tnnt1
AY036118
Lars2
Tac4
Gm13373
EGFP
Bex1
Lbp
Anxa3
Ccl2
Dhcr24
Myod1
Idi1
Vgll2
Asb5
Msmo1
Cyp51
Sqle
Fdps
Nr4a3
Mt2
Mt1
Cfh
Hoxc10
Nnmt
Plekha3
Clip1
Gm26669
Id1

**Figure S4. Higher preservation of transcriptional and functional features of EOM stem cells and FAPs during cancer cachexia.**

**(A)** FACS gating strategy (left) and relative quantification of FAP percentage (right) in EOM and TA muscles from control and cachectic mice. FAPs were isolated as negative for CD31 and CD45 in APC and positive for SCA-1 in Pacific Blue (control: n=7/muscle type; cachexia: n=6/muscle type).

**(B)** Histogram (left) and quantification (right) of Side Scatter (SSC-A) of FAPs from control and cachectic EOM and TA muscles (control: n=7/muscle type; cachexia: n=6/muscle type).

**(C)** Percentage of EdU+ (left) and Myogenin+ (right) myoblasts after 62 h in culture as shown in Figure 4F. MuSCs were exposed to $10^{-6}$ M EdU for 2 h (EdU: n=5/group) (Myogenin: EOM CTR: n=5; EOM LLC1: n=5; TA CTR: n=5; TA LLC1: n=4).

**(D)** Heatmap from scRNA-seq dataset representing the top 10 marker genes from control and cachectic extraocular and TA MuSCs.

Data are mean±s.d. One-way ANOVA test; ns, non-significant ($P>0.05$), *$P<0.05$, ****$P<0.0001$.

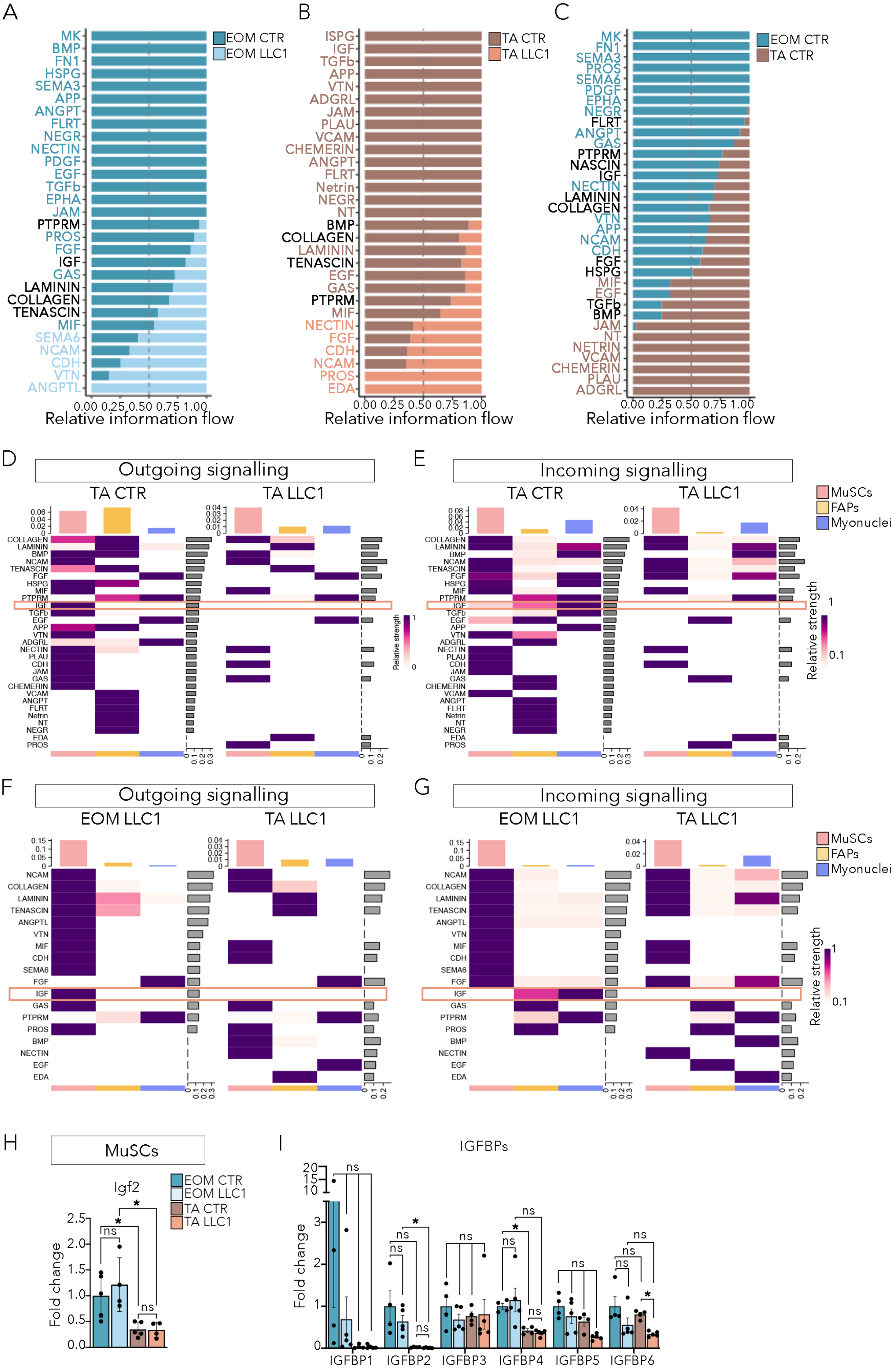

A
MK
BMP
FN1
HSPG
SEMA3
APP
ANGPT
FLRT
NEGR
NECTIN
PDGF
EGF
TGFb
EPHA
JAM
PTPRM
PROS
FGF
IGF
GAS
LAMININ
COLLAGEN
TENASCIN
MIF
SEMA6
NCAM
CDH
VTN
ANGPTL
0.00 0.25 0.50 0.75 1.00
Relative information flow
EOM CTR
EOM LLC1
B
ISPG
IGF
TGFb
APP
VTN
ADGRL
JAM
PLAU
VCAM
CHEMERIN
ANGPT
FLRT
Netrin
NEGR
NT
BMP
COLLAGEN
LAMININ
TENASCIN
EGF
GAS
PTPRM
MIF
NECTIN
FGF
CDH
NCAM
PROS
EDA
0.00 0.25 0.50 0.75 1.00
Relative information flow
TA CTR
TA LLC1
C
MK
FN1
SEMA3
PROS
SEMA6
PDGF
EPHA
NEGR
FLRT
ANGPT
GAS
PTPRM
NASCIN
IGF
NECTIN
LAMININ
COLLAGEN
VTN
APP
NCAM
CDH
FGF
HSPG
MIF
EGF
TGFb
BMP
JAM
NT
NETRIN
VCAM
CHEMERIN
PLAU
ADGRL
0.00 0.25 0.50 0.75 1.00
Relative information flow
EOM CTR
TA CTR
D
Outgoing signalling
TA CTR
TA LLC1
0.06 0.04 0.02 0
0.04 0.03 0.02 0.01 0
COLLAGEN
LAMININ
BMP
NCAM
TENASCIN
FGF
HSPG
MIF
PTPRM
IGF
TGFb
EGF
APP
VTN
ADGRL
NECTIN
PLAU
CDH
JAM
GAS
CHEMERIN
VCAM
ANGPT
FLRT
Netrin
NT
NEGR
EDA
PROS
0 0.1 0.2 0.3
0 0.1 0.2
Relative strength
1
0
E
Incoming signalling
TA CTR
TA LLC1
0.08 0.06 0.04 0.02 0
0.04 0.02 0
COLLAGEN
LAMININ
BMP
NCAM
TENASCIN
FGF
HSPG
MIF
PTPRM
IGF
TGFb
EGF
APP
VTN
ADGRL
NECTIN
PLAU
CDH
JAM
GAS
CHEMERIN
VCAM
ANGPT
FLRT
Netrin
NT
NEGR
EDA
PROS
0 0.1 0.2 0.3
0 0.1 0.2
MuSCs
FAPs
Myonuclei
Relative strength
1
0.1
F
Outgoing signalling
EOM LLC1
TA LLC1
0.15 0.1 0.05 0
0.04 0.03 0.02 0.01 0
NCAM
COLLAGEN
LAMININ
TENASCIN
ANGPTL
VTN
MIF
CDH
SEMA6
FGF
IGF
GAS
PTPRM
PROS
BMP
NECTIN
EGF
EDA
0 0.1 0.2 0.3
0 0.1 0.2
G
Incoming signalling
EOM LLC1
TA LLC1
0.15 0.1 0.05 0
0.04 0.02 0
NCAM
COLLAGEN
LAMININ
TENASCIN
ANGPTL
VTN
MIF
CDH
SEMA6
FGF
IGF
GAS
PTPRM
PROS
BMP
NECTIN
EGF
EDA
0 0.1 0.2 0.3
0 0.1 0.2
MuSCs
FAPs
Myonuclei
Relative strength
1
0.1
H
MuSCs
Igf2
Fold change
2.5
2.0
1.5
1.0
0.5
0.0
ns
*
*
ns
EOM CTR
EOM LLC1
TA CTR
TA LLC1
I
IGFBPs
Fold change
20
15
10
3
2
1
0
ns
ns
ns
*
ns
ns
ns
*
ns
ns
ns
ns
ns
ns
*
IGFBP1
IGFBP2
IGFBP3
IGFBP4
IGFBP5
IGFBP6

**Figure S5. Divergent regulation of intercellular signalling between control and cachectic muscles.**

**(A-C)** Bar plot representing the most enriched signalling pathways in control and cachectic EOM (A), in control and cachectic TA (B), and in control EOM and TA muscles (C). All significant signalling pathways between EOM and TA were ranked based on differences in overall information flow within the inferred networks.

**(D-E)** Heatmap representing outgoing (D) and incoming (E) signalling pathways in TA from control and cachectic mice, separated per cell population. Heatmaps display the relative strength of a signalling pathway across cell populations (scaled by row). The coloured bar plot (Top) shows the total signalling strength of each cell group. The grey bar plot (right-side) shows the combined signalling strength of each pathway across cell populations.

**(F-G)** Heatmap representing outgoing (F) and incoming (G) signalling pathways in EOM and TA from cachectic mice, separated per cell population, as in D-E.

**(H)** RT-qPCR for Igf2 gene expressed as fold change. RNA extraction was performed immediately following MuSCs isolation (control: n=15/muscle type; cachexia: n=12/muscle type). Each dot represents a pool of 3 mice.

**(I)** RT-qPCR for Igfbp genes expressed as fold change (control: n=4/muscle type; cachexia: n=5/muscle type). Data are mean±s.d. except in 5I where data are shown as mean±s.e.m. One-way ANOVA test; ns, non-significant ($P>0.05$), *$P<0.05$.

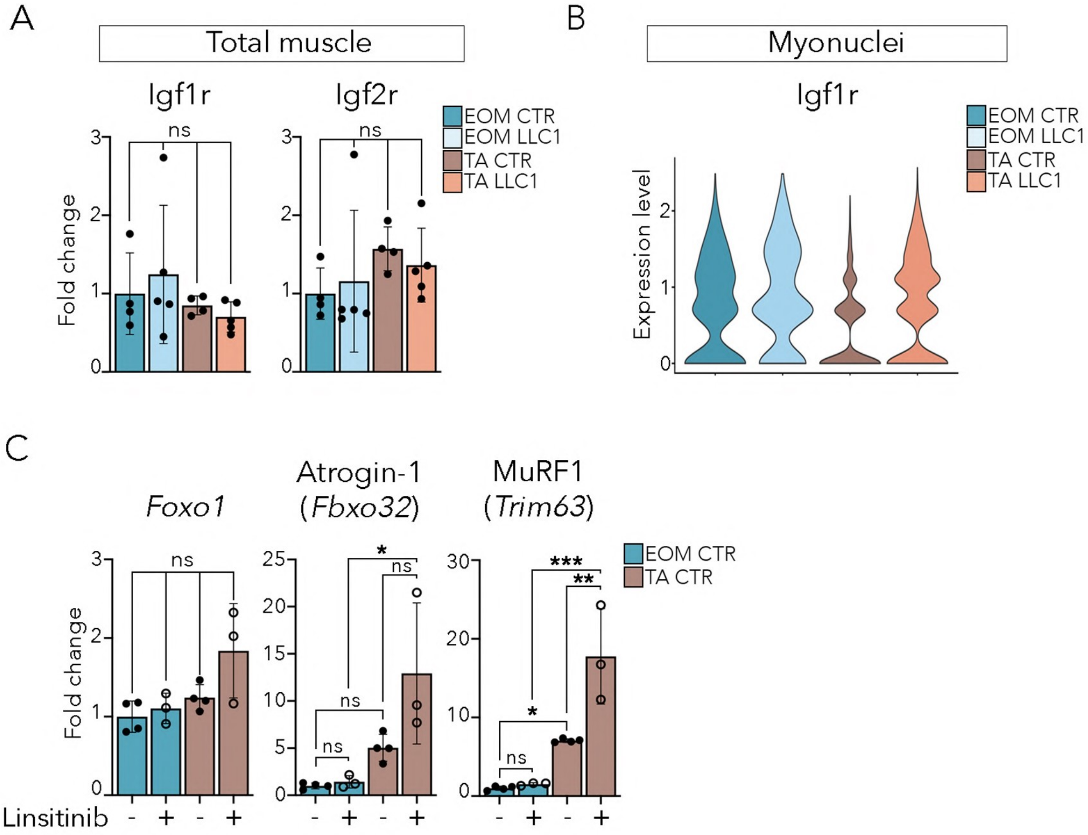

**Figure S6. IGF receptors are ubiquitously expressed in control and cachectic muscles.**

**(A)** RT-qPCR for *Igf1r* and *Igf2r* genes on total muscles from control and cachectic mice, expressed as fold change (control: n=4/muscle type; cachexia: n=5/muscle type).

**(B)** Violin plot representing *Igf1r* expression in myonuclei from our single nuclei RNA-seq dataset.

**(C)** Fold change quantification of Foxo1, Atrogin-1 (*Fbxo32*) and MuRF1 (*Trim63*) gene expression by RT-qPCR in control and linsitinib-treated mice (control: n=4/muscle type; linsitinib: n=3/muscle type).

Data are mean±s.d. One-way ANOVA test; ns, non-significant ($P>0.05$), *$P<0.05$, **$P<0.01$, ***$P<0.001$.

### Key resources table

| Reagent or resource | Source | Identifier | Additional information |
|---|---|---|---|
| **Antibodies** | | | |
| Alexa Fluor 633 F(ab')2 Fragment of Goat Anti-Rabbit IgG (H+L) | Life Technologies | Cat#: A-21072 RRID:AB_2535733 | IF (1:500) |
| Alexa Fluor 555 F(ab')2 Fragment of Goat Anti-Rabbit IgG (H+L) | Life Technologies | Cat#: A-21430 RRID:AB_2535851 | IF (1:500) |
| Alexa Fluor 488 F(ab')2 Fragment of Goat Anti-Rabbit IgG (H+L) | Life Technologies | Cat#: A-11070 RRID:AB_2534114 | IF (1:500) |
| Alexa Fluor® 488 Goat Anti-Chicken IgG (H+L) Antibody | Invitrogen | Cat#: A-11039 RRID: AB_142924 | WB (1:5000) |
| Alexa Fluor 633 Goat Anti-Mouse IgG1 (γ1) | Life Technologies | Cat#: A 21126 RRID:AB_2535768 | IF (1:500) |
| Alexa Fluor488 AffiniPure Goat Anti-Mouse IgG1 (γ1) | Jackson ImmunoResearch | Cat#: 115-545-205 RRID:AB_2338854 | IF (1:500) |
| Alexa Fluor® 633 Goat Anti-Mouse IgG2b (γ2b) | Life Technologies | Cat#: A21146 RRID:AB_1500899 | IF (1:500) |
| Cy3-AffiniPure Goat Anti-Mouse IgG1 (γ1) | Jackson ImmunoResearch | Cat#: 115-165-205 RRID:AB_2338694 | IF (1:500) |
| Cy3-AffiniPure Goat Anti-Mouse IgG2a (γ2a) | Jackson ImmunoResearch | Cat#: 115-165-206 RRID:AB_2338695 | IF (1:500) |
| Goat anti-Mouse IgG (H+L) HRP | Thermo Fisher Scientific | Cat#: 31430, RRID:AB_228307 | WB (1:5000) |
| Goat anti-Rabbit IgG (H+L) HRP | Thermo Fisher Scientific | Cat#: 31460, RRID:AB_228341 | WB (1:5000) |
| Actin hFAB™ Rhodamine | Bio-Rad | Cat#: 12004163, RRID:AB_2861334 | WB (1:5000) |
| P-AKT | Cell Signaling Technology | Cat# 9271, RRID:AB_329825 | WB (1:1000) |
| AKT | Cell Signaling Technology | Cat# 9272, RRID:AB_329827 | WB (1:1000) |
| CD31 (Alexa Fluor® 647) [clone: MEC13.3] | BioLegend | Cat# 102516, RRID:AB_2161029 | FACS (1:75) |
| CD45 APC, Clone: 30-F11 | BD Biosciences | Cat# 559864, RRID:AB_398672 | FACS (1:75) |
| Histone H3 | Abcam | Cat# ab1791, RRID:AB_302613 | WB (1:20000) |
| Laminin (Rabbit) Sigma L9393 | Sigma | Cat#: L9393, RRID:AB_477163 | IF (1:1000) |
| LC3B (E5Q2K) Alexa Fluor® 488 Conjugate | Cell Signaling Technology | Cat#: 98557, RRID:AB_2800018 | IF (1:200) |
| LC3 | Proteintech | Cat#: 14600-1-AP, RRID:AB_2137737 | IF (1:500); WB (1:1000) |
| MAFbx (F-9) | Santa Cruz Biotechnology | Cat# sc-166806, RRID:AB_2246982 | WB (1:1000) |
| MuRF1 (C-11) | Santa Cruz Biotechnology | Cat# sc-398608, RRID:AB_2819249 | WB (1:1000) |
| pan-RAS | Proteintech | Cat# 81615-1-RR, RRID:AB_2935567 | WB (1:50000) |
| Phospho p44/42 MAPK (Erk1/2) (Thr202/Tyr204) (D13.14.4E) | Cell Signaling Technology | Cat# 4370, RRID:AB_2315112 | WB (1:1000) |
| P44/42 MAPK (Erk1/2) | Cell Signaling Technology | Cat# 4695, RRID:AB_390779 | WB (1:1000) |
| Phospho-p70 S6 Kinase (Thr389) | Cell Signaling Technology | Cat# 9234, RRID:AB_2269803 | WB (1:1000) |
| P70 S6 Kinase | Cell Signaling Technology | Cat# 9202, RRID:AB_331676 | WB (1:1000) |
| Sca-1 Pacific Blue™ anti-mouse (Ly-6A/E) | BioLegend | Cat# 108120, RRID:AB_493273 | FACS (1:75) |
| TOMM40 CoraLite Plus 488conjugated | Proteintech | Cat#: CL488-18409, RRID:AB_2923744 | IF (1:200) |
| Tomm40 | Proteintech | Cat#: 18409-1-AP, RRID: AB_2303725 | IF (1:500) |
| Tubulin hFAB™ Rhodamine | Bio-Rad | Cat#: 12004165, RRID:AB_2884950 | WB (1:5000) |
| **Chemicals, peptides, and recombinant proteins** | | | |
| Bovine Serum Albumin (BSA) Fraction V, US Origin, lyophilized powder | PAN-Biotech | Cat#: P06-1391100 | |
| Clarity Max Western ECL Substrate | Bio-Rad | Cat#: 1705062 | |
| Hoechst 33342 | Thermo Scientific | Cat#: H3570 | |
| Isopentane | VWR | Cat#: 24872.298 | |
| Linsitinib | MedChem Express | Cat#: HY-10191 | |
| Paraformaldehyde | Electron Microscopy Sciences | Cat#: 15710 | |
| PhosSTOP™ | Roche | Cat#: 4906845001 | |
| Quick Start™ Bradford 1x Dye Reagent | Bio-Rad | Cat#: 5000205 | |

| | | | |
|---|---|---|---|
| SIGMAFAST™ Protease Inhibitor Tablets | Sigma | Cat#: S8820 | |
| SuperScriptIII | Life Technologies | Cat#: 18080093 | |
| SYBR green master mix | Roche | Cat#: 4913914001 | |
| Tween 20 | Sigma | Cat#: P1379 | |
| Trans-Blot Turbo Mini 0.2 µm PVDF Transfer Packs | Bio-Rad | Cat#: 1704156 | |
| Triton X-100 | Sigma | Cat#: T8787 | |
| TrypLE | ThermoFisher | Cat#: 12604013 | |
| 4x Laemmli Sample Buffer | Bio-Rad | Cat#: 1610747 | |
| 4–15% Mini-PROTEAN™ TGX Stain-Free™ Protein Gels, 15 well, 15 µl | Bio-Rad | Cat#: 4568086 | |
| Nutrient Mixture F-10 Ham, with L-glutamine, without sodium bicarbonate, powder, suitable for cell culture | Sigma-Aldrich | Cat#: N6635 | |
| Collagenase Type CLS-2 | Serlabo Technologies | Cat#: WOLS04177 | |
| Gibco™ Dispase II, powder | Fisher Scientific | Cat#: 11510536 | |
| Gibco™ DMEM, high glucose, GlutaMAX™ Supplement, pyruvate | Fisher Scientific | Cat#: 31966047 | |
| DMEM/F-12, GlutaMAX™ Supplement Ref Gibco 31331093 | Fisher Scientific | Cat#: 11524436 | |
| Horse Serum, New Zealand origin Gibco™ 16050122 | Fisher Scientific | Cat#: 11510516 | |
| Fetal Bovine Serum, Qualified, USDA approved Regions | Fisher Scientific | Cat#: 10-437-028 | |
| Goat Serum | Fisher Scientific | Cat#: 11540526 | |
| Corning® Matrigel® Basement Membrane Matrix, *LDEV-Free, 10mL | Dominique Dutscher | Cat#: 354234 | |
| Penicillin -Streptomycin | Sigma-Aldrich | Cat#: P4333 | |
| MitoTracker DeepRed FM | Life Technologies | Cat#: M22426 | FACS (1:15000) |
| TMRE | ThermoFisher | Cat#: T669 | FACS (1:5000) |
| LysoTracker | ThermoFisher | Cat#: L12492 | FACS (1:20000) |
| CellROX | Life Technologies | Cat#: C10491 | FACS (1:500) |
| MitoSOX | Invitrogen | Cat#: M36007 | FACS (1:500) |
| **Critical commercial assays** | | | |
| Direct-zol RNA Microprep Kits | Zymo Research | Cat#: R2061 | |
| EdU Click-iT™ Plus | Life Technologies | Cat#: C10640 | |
| Agilent High Sensitivity DNA Kit | Agilent | Cat#: 5067-4626 | |
| Agilent High Sensitivity DNA Reagents | Agilent | Cat#: 5067-4627 | |
| Chromium Next GEM Chip G Single Cell Kit, 16 rxns | 10X Genomics | Cat#: 1000127 | |
| Chromium Next GEM Single Cell 3' GEM, Library & Gel Bead Kit v3.1, 4 rxns | 10X Genomics | Cat#: 1000128 | |
| NextSeq™ 500/550 High Output Kit v2.5 | Illumina | Cat#: 20024906 | |
| Qubit dsDNA HS Assay Kit | Life Technologies | Cat#: Q32854 | |
| Deposited data | | | |
| Raw and analysed single nuclei RNA-sequencing data | Korb et al.; This paper | GEO: GSE322891 (Control samples); GEO: GSE322791 (Cachexia samples) | |
| Raw and analysed single cell RNA-sequencing data | Di Girolamo et al. 2024; This paper | GEO: GSE244964 (Control samples); GEO: GSE322573 (Cachexia samples) | |
| Raw and analysed RNA-sequencing data | Li et al. 2024 | GEO: GSE249484 | |
| Raw and analysed single cell RNA-sequencing data | Taglietti et al. 2023 | GEO: GSE205629 | |
| **Experimental models: Cell lines** | | | |
| Lewis Lung Carcinoma Cells LL/2 (LLC1) | ATCC | Cat#: CRL-1642; RRID:CVCL_4358 | |
| **Experimental models: Organisms/strains** | | | |
| Mouse C57Bl/6NRJ *TgPax7ngfp* | Dr. Shahragim Tajbakhsh (Institut Pasteur, France) | MGI:5308730 | PMID:19531352 |
| Mouse C57Bl/6NRJ | Janvier Labs | MGI:3028467 | |

| **Oligonucleotides** | | | |
|---|---|---|---|
| See Table S1 for a detailed primer list | This paper | N/A | |
| **Software and algorithms** | | | |
| Fiji v. 2.9.0 | ImageJ2 | https://imagej.net/ij/ | |
| Prism v. 10 | GraphPad Software, LLC | https://www.graphpad.com/scientificsoftware/prism/ | |
| R v. 4.5.1 | Rstudio | http://r-project.org | |
| Imaris v.10.2.0. | Imaris | https://imaris.oxinst.com/ | |
| FlowJo v.10.8.2 | Becton Dickinson (BD) | https://flowjo.com/ | |
| CellChat v. 2.1.0 | Jin et al. | https://github.com/sqjin/CellChat | |
| CellRanger v. 7.2.0 | 10 x Genomics | 10xgenomics.com | for snRNA-seq |
| CellRanger v. 4.0.0 | 10 x Genomics | 10xgenomics.com | for scRNA-seq |
| Seurat v. 4.3.0 | Satija et al. | https://satijalab.org/seurat | |
| Scanpy v. 1.9.1 | 10.1186/s13059-017-1382-0 | https://github.com/scverse/scanpy | |
| scMetabolism v. 0.2.1 | Wu et al. | https://github.com/wu-yc/scMetabolism | |
| decoupleR v. 2.14.0 | Badia-i-Mompel et al. | https://saezlab.github.io/decoupleR/ | |
| Python v. 3.8.15 | Python Software Foundation | https://www.python.org/ | |
| Harmony v. 5.23 | Amira (ThermoFisher scientific) | https://www.thermofisher.com/fr/fr/home/electron-microscopy/products/software-em-3d-vis/amira-software.html | |

**Table S1. List of primers**

| Mouse RT-qPCR primer | Sequence (5’ → 3’) |
| --- | --- |
| Atg5_F | TAGAATATATCAGACCACGACG |
| Atg5_R | CTCCTCTTCTCTCCATCTTC |
| Fbxo32_F | ACCTGCTGGTGGAAAACATC |
| Fbxo32_R | CTTCGTGTTCCTTGCACATC |
| Igf1_F | ATGCTCTTCAGTTCGTGTGTG |
| Igf1_R | AGTCTCCTCAGATCACAGCTC |
| Igf2_F | TGTTGACACGCTTCAGTTTGT |
| Igfbp1_F | GATCGCCGACCTCAAGAAATG |
| Igfbp1_R | CCATTCTTGTTGCAGTTTGGC |
| Igfbp2_F | CTGTGTTCCGGGAGAAGGTC |
| Igfbp2_R | CTGGTCCAACTCCTGCTGG |
| Igfbp3_F | TGAGTCTCAAAGCACAGACAC |
| Igfbp3_R | CAGCACATTGAGGAACTTCAG |
| Igfbp4_F | GATGAAGATCGTGGGGACAC |
| Igfbp4_R | CGGTCACAGTTTGGAATGG |
| Igfbp5_F | CGCGGGGTTTGCCTCAACGA |
| Igfbp5_R | CTGCGGCAGGGGCCTTGTTC |
| Igfbp6_F | CCAATCCTGTTCAAGATAGTG |
| Igfbp6_R | GTCACAGTTTGGCACATAGAG |
| Igfbp7_F | GAGAAGGCCATCACCCAGGTCAGC |
| Igfbp7_R | GGATCCCGATGACCTCACAGCTCAAG |
| Igf2_R | AAGCAGCACTCTTCCACGAT |
| Map1lc3b_F | ACAAAGAGTGGAAGATGTCCGGCT |
| Map1lc3b_R | TGCAAGCGCCGTCTGATTATCTTG |
| Rpl13_F | CGATAGTGCATCTTGGCCTTTT |
| Rpl13_R | GTGGTCCCTGCTGCTCTCAAG |
| Trim63_F | CCTGCATGTGCTCAGTGAGGA |
| Trim63_R | CTTCTTGGGTAACATCGTACAAGC |
| **mtDNA qPCR** | **Sequence (5’ → 3’)** |
| b-Actin_F | GTGACGTTGACATCCGTAAAGA |
| b-Actin_R | CCTCACCAAGCTAAGGATGC |
| Mt_tl1_F | GAACAAGGTTTTAAGTCTTACGCA |
| Mt_tl1_R | CTGTAAAGTTTTAAGTTTTATGCG |
| Nd1_F | CTAGCAGAAACAAACCGGGC |
| Nd1_R | CCGGCTGCGTATTCTACGTT |
| 16S_F | CCGCAAGGGAAAGATGAAAGAC |
| 16S_R | TCGTTTGGTTTCGGGGTTTC |
